# Micro-evolution of phage-bacteria interactions in natural populations

**DOI:** 10.64898/2026.12.08.772219

**Authors:** Charles Bernard, Clarisse Labbé, Pauline Daszkowski, Martin Lamarche, Carine Diarra, Karine Cahier, Marie Touchon, Frédérique Le Roux, Eduardo P. C. Rocha

## Abstract

Phage-bacteria antagonistic coevolution has traditionally been studied at opposite ends of the evolutionary timescale. In laboratory clonal systems, resistance often evolves rapidly by mutations in receptors. In natural communities, studies on distantly related isolates reveal modular networks shaped by adsorption specificity. To understand how these processes unfold at the microevolutionary scale in nature, we quantified 26,713 interactions between *Vibrio crassostreae* and lytic phages from six genera, using dense sampling of both partners. Quantifying infection efficiency revealed varying phylogenetic inertia among related phages, and mapping these efficiencies onto phage and host phylogenies exposed adaptive processes missed by profile-based clustering. We found no trade-off between infection efficiency and host range breadth: generalists infected shared hosts as efficiently as specialists while infecting additional hosts at lower efficiencies. Within previously identified adsorption modules, contrasting architectures emerged: submodules associated with defense/anti-defense variation and nested structures arising from recurrent phage diversification. Genetic associations, supported by targeted validation, linked variation in interaction profiles to mobile genetic element’s integration, phage recombination, and replacement of receptor alleles and defense systems. Together, these results show that broad adsorption modules conceal diverse microevolutionary dynamics, shaped by genetic variation in both partners and extending beyond the receptor mutations typical of laboratory systems.

## Introduction

Bacteriophage (phage)-bacteria interactions shape microbial communities and can affect the health of multicellular organisms^1^. Bacteria evolve resistance to phage infection by modifying cell receptors and the repertoires of intracellular defense systems^2,3^, while phages respond by evolving receptor binding proteins and anti-defense systems to overcome bacterial resistance^4,5^. The outcomes of these antagonistic coevolutionary processes are typically captured in qualitative phage-bacteria infection matrices^6,7^. These matrices are generated by testing collections of isolated phages against cultured bacterial strains in pairwise infection assays often scored as binary outcomes based on the presence of clearing or plaque formation at a single phage concentration^8–10^. Interaction matrices are “modular” when distinct groups of phages infect distinct groups of hosts and “nested” when there are parallel gradients in bacterial susceptibility and phage infectivity. Nested matrices are frequently observed in laboratory coevolution experiments^7,10–12^.

Much of our understanding of phage-bacteria coevolution comes from laboratory experiments in which clones of bacteria and phage are propagated together ^1,13^. In these simplified controlled systems, bacterial resistance often evolves rapidly through mutations or deletions that modify or inactivate receptors^10,12,14^. Such changes may impose fitness costs that depend on environmental conditions and ecological interactions, potentially limiting their persistence in natural populations^15–17^. Natural communities also contain diverse coexisting bacterial and phage lineages, providing opportunities for horizontal gene transfer that are limited in many clonal laboratory experiments^18–20^. These exchanges provide access to diverse defense and anti-defense systems that can alter infection outcomes^9,21–23^. In these natural systems, ecological interactions and evolutionary change occur on similar timescales, such that interaction networks reflect contemporaneous genetic variation among isolates. How this variation shapes network structure remains poorly understood. Addressing this question requires dense sampling of both partners from natural populations, coupled with phylogenetic and genomic analyses.

To investigate how phage-bacteria interaction networks are structured in natural populations, we use a model system comprising oysters, *Vibrio crassostreae*, and its phages^24,25^. Most *V. crassostreae* isolates fall into eight major phylogenetic clades, several of which (V2–V5 and V8) are phylo-pathotypes associated with oyster disease^9,26^. In contrast, members of clade V1 generally lack the virulence plasmid pGV, are more frequently isolated from seawater, and show a weaker association with the oyster niche^27^. We previously constructed a binary phage-bacteria interaction matrix comprising 157 *V. crassostreae* strains and 75 phages that was primarily structured by adsorption specificity^9^. Members of each phage genus adsorbed almost exclusively to isolates from a specific bacterial clade, except for a recently described generalist phage belonging to the genus *Schizotequatrovirus*^28^. Such interaction modules caused by adsorption specificity have been reported in other phage-bacteria systems^8,29,30^. However, these studies, including our previous work, primarily examined interactions across distantly related phage genera, leaving the extent and genetic basis of variation within modules largely unexplored.

Here, we resolve fine-scale variation within six previously identified interaction modules through dense sampling of both bacterial hosts and phages. We draw on a much-expanded collection of 606 *Vibrio crassostreae* strains and 1,268 phages isolated from the same natural system over multiple years^27^. By combining quantitative infection assays with phylogenetic analyses of both partners, we examine how interaction profiles vary among closely related isolates, how this variation shapes network structure, and what infection efficiency reveals beyond binary scoring. Comparative genomic analyses and targeted genetic experiments further allow us to identify determinants of infection and susceptibility and investigate the processes underlying their evolution.

## Results

### Quantitative resolution of interaction modules

We densely sampled five previously identified interaction modules involving virulent phages and added a sixth comprising phage-plasmids recovered during the 2021 sampling campaign (Liang et al. 2026): V1A (27×27, 10× larger), V1B (275×27, 68×), V1C (34×24, 68×), V8 (69×68, 30x), V2 (75×65, 348×) and V5 (73×112, new) (**Figure 1**). Together, these matrices include 553 phages from six genera and 272 *Vibrio crassostreae* isolates from four major clades (V1, V2, V5, and V8), representing 26,713 interactions. To assess the specificity of interactions outside the targeted modules, we also tested V2 phages against 34 bacterial strains outside clade V2; all combinations were classified as resistant (**Figure S1**), supporting our focus on within-module interactions.

**Figure 1:**
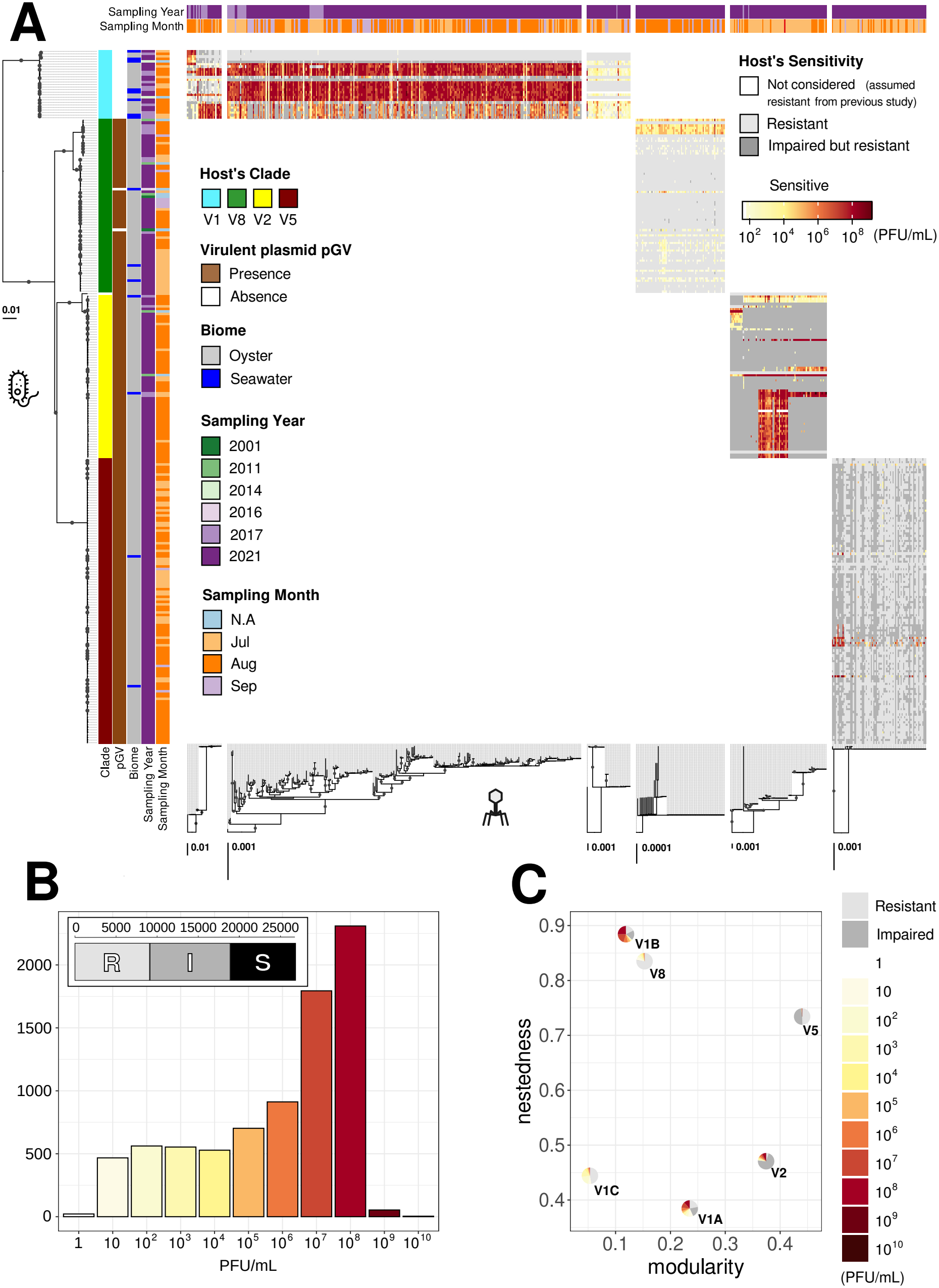
Quantitative matrices for the six phage-bacteria interaction modules. **A.** Each matrix represents an interaction module between a phage genus and its corresponding host clade (note: matrix V1A = module P1_11 in ^9^, V1B = P1_12, V1C = P1_15, V8 = P8_8, V2 = P2_4 while V5 is a new module). Rows correspond to *Vibrio crassostreae* strains, and columns to phages, both ordered according to their core genome phylogenies (host tree on the left and trees of phage genera below each matrix). Host tree branch lengths reflect average nucleotide substitutions per site; phage trees show average amino acid substitutions per site (see corresponding scale bars). Black dots on branches indicate high bootstrap support: 100% for hosts, 90% for phages. Four color strips aligned with the host phylogeny convey information on the different *V. crassostreae* isolates: 1) clade membership 2) detection status of the virulent pGV plasmid^26,27^, 3) Year of sampling, 4) Month of sampling. Phage sampling dates are shown at the top (all phages were isolated from oyster + seawater mixtures). Each matrix cell indicates phage infection efficiency (in PFU/mL; see legend). Light grey cells mark phage-resistant hosts (R); dark grey cells represent impaired hosts where adsorption occurs but no viable phage is produced (I). **B.** Distribution of interaction outcomes, accounting for all 6 quantitative matrices. **C.** Structural properties of the interaction matrices. The scatter plot summarizes the nestedness (Weighted-Interaction Nestedness Estimator) and modularity (Newman’s modularity Q) of each matrix.

We tested serial dilutions of each phage lysate on bacterial lawns to distinguish three interaction outcomes and quantify infection efficiency. Interactions producing discrete plaques were classified as sensitive (S), with titers ranging from 1 to 10¹^0^ plaque-forming units per mL (PFU/mL). Clearing without discrete plaque formation was classified as “impaired but resistant” (I), used here as a proxy for adsorption without detectable productive infection. Interactions producing neither clearing nor plaques were classified as resistant (R). Across the six matrices, 7,908 interactions were sensitive (29.6%), 9,076 were impaired but resistant (34.0%), and 9,729 were resistant (36.4%) (**Table S1, Figure 1B**). Whereas our previous species-wide matrix contained 96.2% negative outcomes^9^, targeting within-module variation yielded a dataset enriched in productive infections and clearing phenotypes.

To account for differences in phage stock titers, we compared two normalization approaches: dividing the titer measured on each host by the titer on the phage’s propagation host (efficiency of plating, EOP), or by the highest titer measured for that phage across all tested hosts. These approaches yielded highly correlated values (r > 0.95 across all matrices; **Figures S2, S3**) and reduced systematic differences in absolute titers between phages with otherwise similar infection profiles (**Figure 2**). We chose to use EOP, expressing infection efficiency relative to the propagation host, for subsequent analyses.

**Figure 2.**
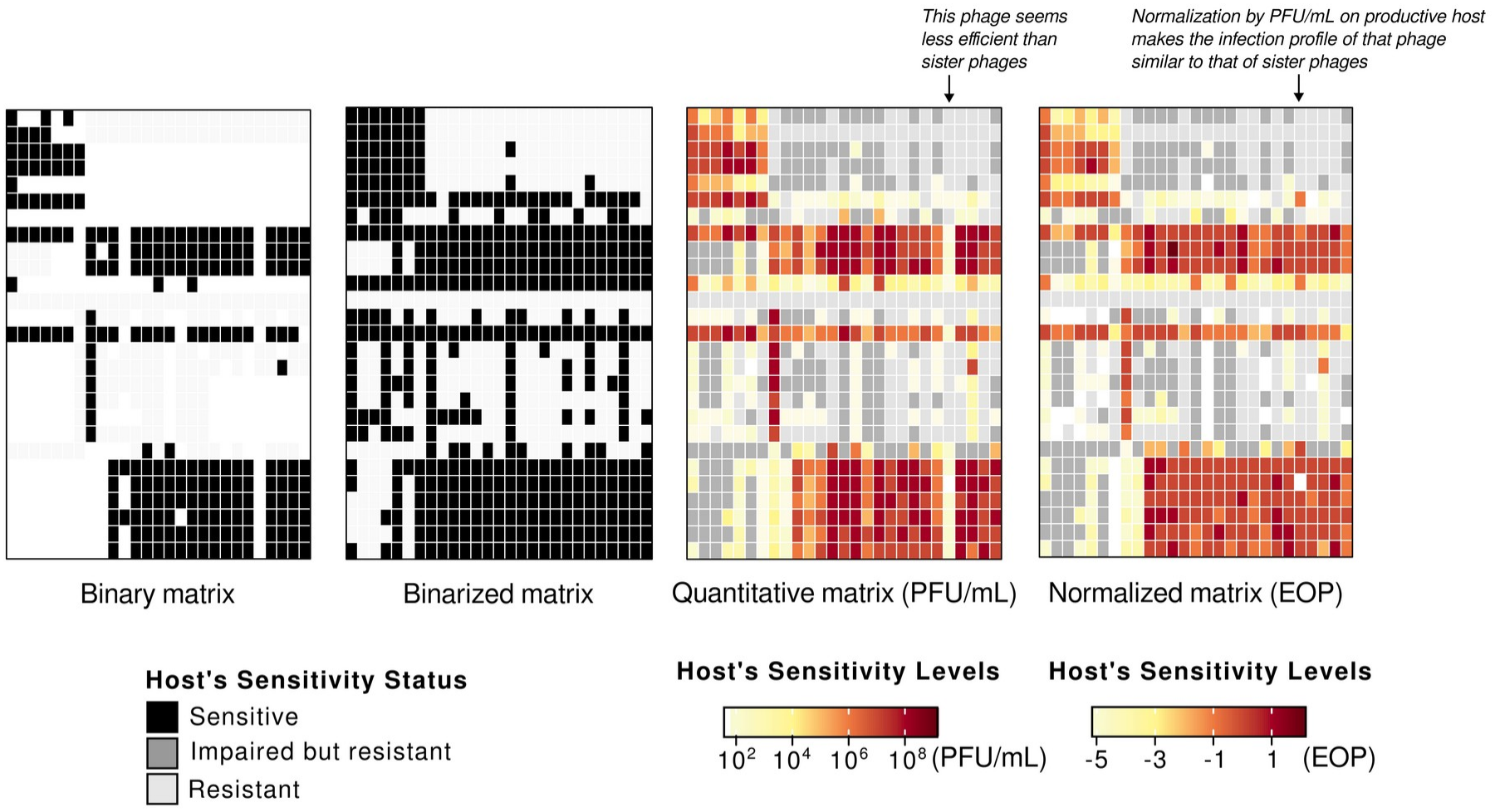
Differences between binary, binarized, quantitative and normalized representations of an illustrative matrix (V1A). The left matrix mimics the binary matrix that would have been obtained experimentally using a fixed phage concentration. The binarized matrix is obtained computationally from encoding any non-zero PFU/mL value as 1. In the quantitative matrix, infection efficiencies are represented as PFU/mL values. In the EOP matrix, each phage’s infection profile is scaled to its PFU/mL value achieved on the productive host, normalizing all entries for that phage.

We compared the quantitative matrices with two binary representations: one approximating an assay performed at a fixed phage concentration, and another encoding any detectable plaque formation as a positive interaction (**Figure S2**). These representations differed in the interactions retained, but neither captured the variation in infection efficiency across susceptible hosts (**Figures 2, S2, S3**). In contrast, quantitative measurements distinguished hosts supporting efficient plaque formation from additional hosts infected at lower efficiencies.

The relative frequencies of the three phenotypes differed among matrices (**Figure 1C**). Among non-productive interactions, the R phenotype predominated in V1C and V8, consistent with a greater contribution of adsorption barriers, whereas the I phenotype predominated in V2, suggesting a greater contribution of post-adsorption resistance. V1A, V1B, and V5 displayed both phenotypes. Interpretation of V5 additionally requires consideration of the temperate lifestyle of its phage-plasmids, for which lysogenization may contribute to low or undetectable plaque formation.

Distinguishing these outcomes therefore revealed variation within interaction modules that would be obscured by a single binary classification.

### Micro-evolution of infection profiles and host range

To examine how infection profiles vary with evolutionary relatedness, we ordered phages and bacterial strains within each matrix according to their respective phylogenies (**Figure 1; Table S2**). The comparison with traditional representations using hierarchical clustering or nested ranking of infection efficiency reveals key differences, especially in matrices V1B, V8 and V5, where the clear nestedness under nested ranking becomes less apparent under phylogenetic ordering (**Figure S4**). Infection profiles generally became more dissimilar with increasing phylogenetic distance, although the strength of this relationship varied across matrices (Spearman’s ρ ranging from approximately 0 to 0.7; **Figure S5, Table S4**). We quantified phylogenetic inertia in phage infection efficiency on each bacterial host using Pagel’s λ, which measures the tendency of related taxa to have similar traits^31^. Values spanned the full range from 0 to 1 among hosts within individual matrices (**Figure 3A**). Phylogenetic inertia was generally higher in V1A and V2, where groups of phages with similar infection profiles followed the phage phylogeny. It was lower in V1B, where narrow and broad host ranges were interspersed across the phylogeny. Low inertia also occurred where infection profiles varied little among phages, as in V1C and V8, or where productive infections were rare, as in V5. Hence, infection profiles vary at diverse rates, but there are multiple instances of rapid change in all matrices.

**Figure 3.**
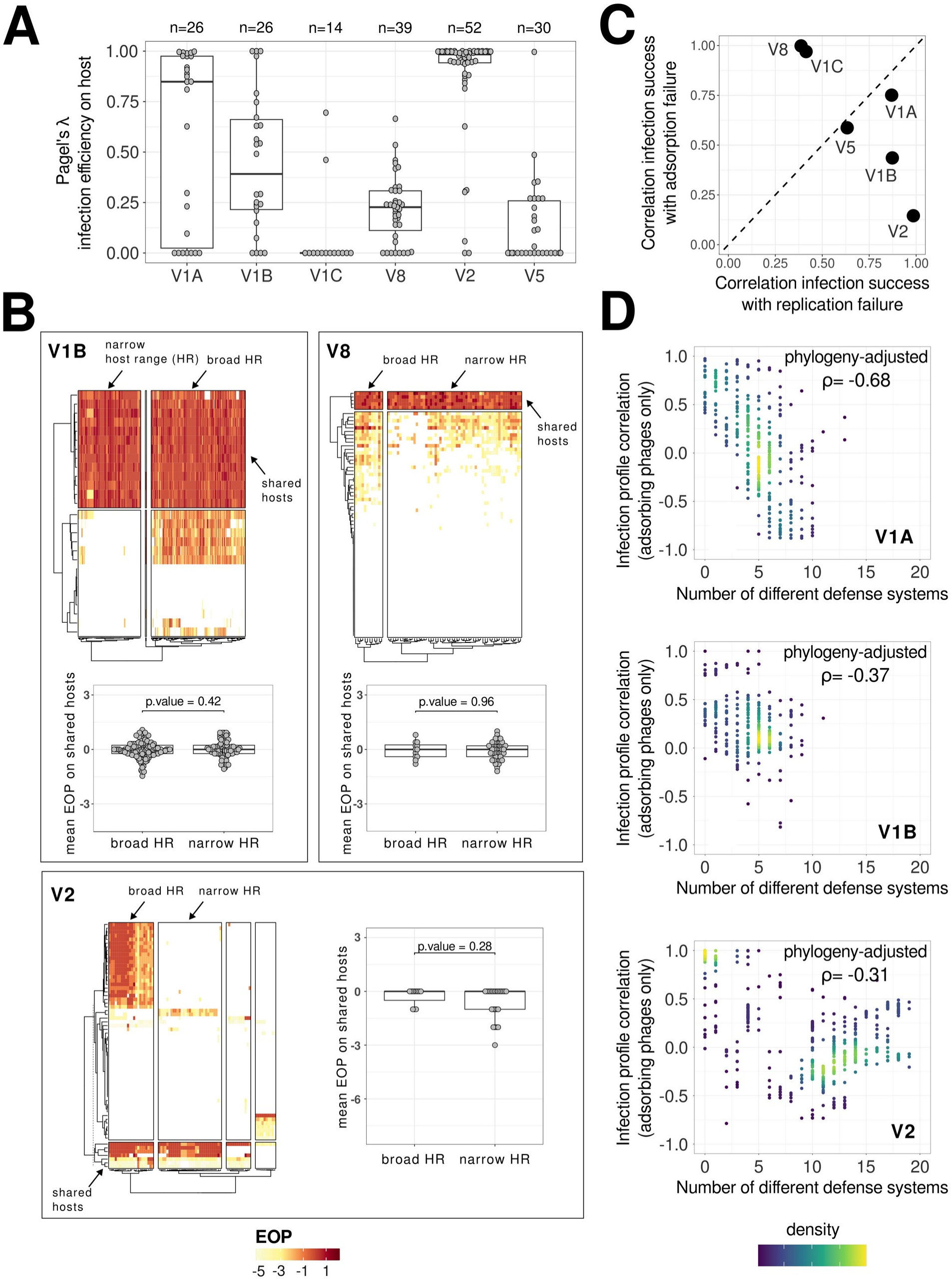
Evolutionary properties of phage host ranges. **A**. Pagel’s λ assesses how well the set of infection efficiency of phages on each host is explained by the core genome phylogeny of the phage genus corresponding to each matrix. **B**. Mean efficiency of each phage on hosts targeted by both specialist and generalist phages. Statistical comparisons of mean efficiencies between generalists and specialists in each matrix were performed using the Mann–Whitney U test; p-values are indicated (non-significant). **C**. Distance correlation of infection successes (0=resistant or impaired but resistant, 1=infection) with adsorption failures (y axis, 0=infection or impaired but resistant, 1=resistant) and post-adsorption replication failures (x axis, 0=infection or resistant, 1=impaired but resistant). **D**. Relation between the spearman’s correlation of infection profiles of two hosts (considering only adsorbing phages) and the number of different systems between these two hosts. The partial spearman’s ρ adjusted for the patristic distance in the phylogeny is given for each plot (all significant).

To quantify specialization within each interaction module, we calculated the Paired Difference Index (PDI) for both phages and bacterial hosts. This index ranges from 0 when interaction efficiencies are homogeneous to 1 when there is a single effective interaction^32^. Because our matrices target selected interaction modules, specialization is defined relative to the partners tested within each matrix. PDI varied widely among both phages and hosts, revealing a wide range of specialization levels within modules (**Figure S6A–B, Table S3**). The binarized matrices, in which any positive PFU/mL is encoded as 1, systematically reduced PDI estimates, particularly at the lower end of the range, showing that binary scoring can overestimate generalism by treating weak and efficient infections equally (**Figure S7A, Table S3**). The median PDI values of phages and bacteria correlate highly in some matrices (>0.75 in V5, V2 and V8) and much less in others (<0.5, in V1B-C, **Figure S6C**). These median values also differ across matrices (**Figure S6**). Specialization therefore varied both within and between interaction modules.

The co-existence of specialists and generalists, especially within nested matrices, could reflect a trade-off between host range breadth and infection efficiency^33^. To test this possibility, we identified specialist and generalist groups in V1B, V8, and V2 using hierarchical clustering of infection efficiency, and compared their efficiencies on shared hosts (**Methods, Figure 3B, S8**). We detected no significant differences between the two groups on these hosts (Mann-Whitney U-tests, all P > 0.05; **Figure 3B, Table S4**). Nevertheless, host range breadth was negatively correlated with mean infection efficiency across infected hosts in all three matrices (Spearman’s ρ from −0.38 to -0.74, all P < 0.0001; **Table S4**). The lower average infection efficiency of generalists was attributable to their ability to infect additional hosts at low efficiencies, rather than to reduced efficiency on hosts shared with specialists. Thus, we found no detectable trade-off between host range breadth and infection efficiency at this microevolutionary scale.

### Timescale-dependent patterns of phage-bacteria interactions

Our dense sampling of phage-bacteria interactions within previously identified adsorption modules reveals substructures at shorter timescales: some are significantly modular (V1A, V2), others are significantly nested (V1C, V8, and V5), and one is both (V1B) (**Figure 1C**, statistics in **Table S5**). Quantitative matrices and their binarized counterparts, in which any detectable plaque formation was encoded as a positive interaction, yielded similar modularity and nestedness values (mean differences of -0.01 and -0.04, respectively; **Figure S7B, Table S3**). Thus, incorporating infection efficiency largely preserved the overall network structures recovered by binarization. At large scale, this structure is defined by adsorption modules. Within these modules, our results uncover substructures that can take multiple forms.

To examine how these fine-grained structures are shaped by their evolutionary history, we compared matrices ordered by phylogeny with those ordered by hierarchical clustering of infection profiles (**Figure S4**). The similarities in matrices V1A and V2 suggest that modularity resulted from inherited patterns of infection among related bacteria, consistent with high phylogenetic inertia in host range ( **Figure 3A**). In contrast, the most nested matrices (V1B, V8 and V5) show lower phylogenetic inertia ( **Figure 3A**), implying that their nested structures are probably not due to gradual diversification of phages as observed under in-vitro settings, but may instead result from host ranges evolving by abrupt shifts and genetic exchanges. This is especially well illustrated in V1B, where the significant nestedness is less apparent in the phylogenetic grouping, which intersperses phages with narrow and broad host ranges, than in the infection-pattern clustering, which effectively separates them into two groups. This distribution is consistent with repeated shifts between two host range states, distinguished by the ability to infect an additional bacterial subclade.

In our previous analysis at a larger evolutionary timescale, average infection efficiency peaked among contemporary interactions^9^. When we pool all six matrices together, both the infection efficiency and the frequency of productive interactions are likewise highest among contemporary phage-host pairs (**Figure S9C-D**). Yet, this temporal signal was not detected when matrices or their substructures were analysed separately (**Figure S9A**), nor between pairs sampled the same year or 4 years apart (2017 and 2021, **Figure S9B**). Finally, sampling date had little effect on infection patterns across the six interaction matrices, regardless of whether it was measured in days, months, or years (PERMANOVA, **Table S4**). This suggests that when one studies the microevolution of interactions within modules, where phages adsorb and are adapted to the bacterial clade, the timeshift between a phage and a bacterium is no longer predictive of the infection efficiency. Hence, temporal patterns of phage adaptation observed at the species level may primarily reflect the maladaptation of phage genera absent at a given time point, which are unable to adsorb to bacteria co-occurring with the phage genera present at that time, not within-genus adaption.

To assess the contribution of adsorption specificity to the infection patterns within modules, we compared the associations of productive infection, defined as detectable plaque formation, with adsorption and post-adsorption barriers (**Materials and Methods**). Adsorption barriers were more strongly associated with infection outcomes in V8 and V1C, whereas post-adsorption barriers showed stronger associations in V1A, V1B, and V2. Both showed comparable associations in V5 (**Figure 3C**). Thus, the relative importance of adsorption and post-adsorption barriers varies across matrices, independently of whether their internal structures are modular or nested (**Figure 1C**).

To investigate whether variation in bacterial defenses contributed to variations in infection profiles that are not due to broader changes in adsorption, we measured how the similarity in infection-profiles between pairs of hosts varies with the difference in the number of their defense systems, while controlling for their phylogenetic distance (partial Spearman, **Figure 3D**, **Table S4**). Comparisons were restricted to phages adsorbing to both hosts. Correlations were negative in all six matrices, indicating that pairs of hosts differing most in their number of defense systems also differ most in their infection profiles (**Figure 3D, Table S4**). Correlations are moderately negative (>-0.19) in the matrices where adsorption failures explain infection patterns at least as well as post-adsorption failures (V1C, V8 and V5, significant only in V8), and more negative (< - 0.30) in the matrices were infection patterns correlate best with post-adsorption infection failure (V1A, V1B and V2, all p-values < 10^-9^). Thus, whereas adsorption specificity is a major determinant of infection patterns at larger evolutionary scales, the relative contributions of adsorption and post-adsorption barriers vary at the microevolutionary scale, with bacterial defense systems likely contributing to the latter.

### Genetic determinants of variations in infection profiles

To identify genetic determinants associated with variation in infection profiles, we delimited 45 groups of phages or bacteria with similar profiles (**Methods**, **Table S6,** <u>Supplementary File)</u>. Only one profile from V1B was large enough for GWAS (> 20 genomes, analysis below). Because focal groups are often smaller than the others, we used a measure robust to such imbalance, the Matthews Correlation Coefficient (MCC), to rank the associations between alleles or accessory gene families with the 44 groups of infection profiles (tests in **Table S7**). We identified at least one hit (|MCC| > 0.6) in 40 of the 44 profiles (28 bacterial, 12 viral).

We first focused on bacterial hits belonging to functional categories commonly associated with phage resistance. 20 bacterial profiles had at least one hit in the “Defense-related” proteins, 11 in the “Outer membrane” proteins and 3 in “LPS/EPS-related” proteins (**Figure 4A**). The best hit among defense proteins had almost always higher MCC than the best hit within the two other categories (**Figure 4A**). We complemented this targeted analysis with a functional enrichment analysis for each interaction profile, *i.e.* to assess if the protein families of the highest quality hits (higher than max |MCC| - 0.1) are enriched in specific functions relative to all the families of the pangenome (**Materials and Methods**, **Figure 4A, Table S8**). Most of these top-scoring hits were significantly associated with accessory genes (and not with alleles of core genes), either in the chromosomes or in extrachromosomal elements (but rarely in both). For 9 bacterial interaction profiles, the pool of gene families with the highest scores was significantly enriched in defense-related proteins. The analysis of EggNOG categories revealed that the most frequent functional enrichment concerned the replication, recombination and repair COG category (L), which involves genes encoding proteins involved in DNA metabolism, some of which may contribute to phage defense.

**Figure 4.**
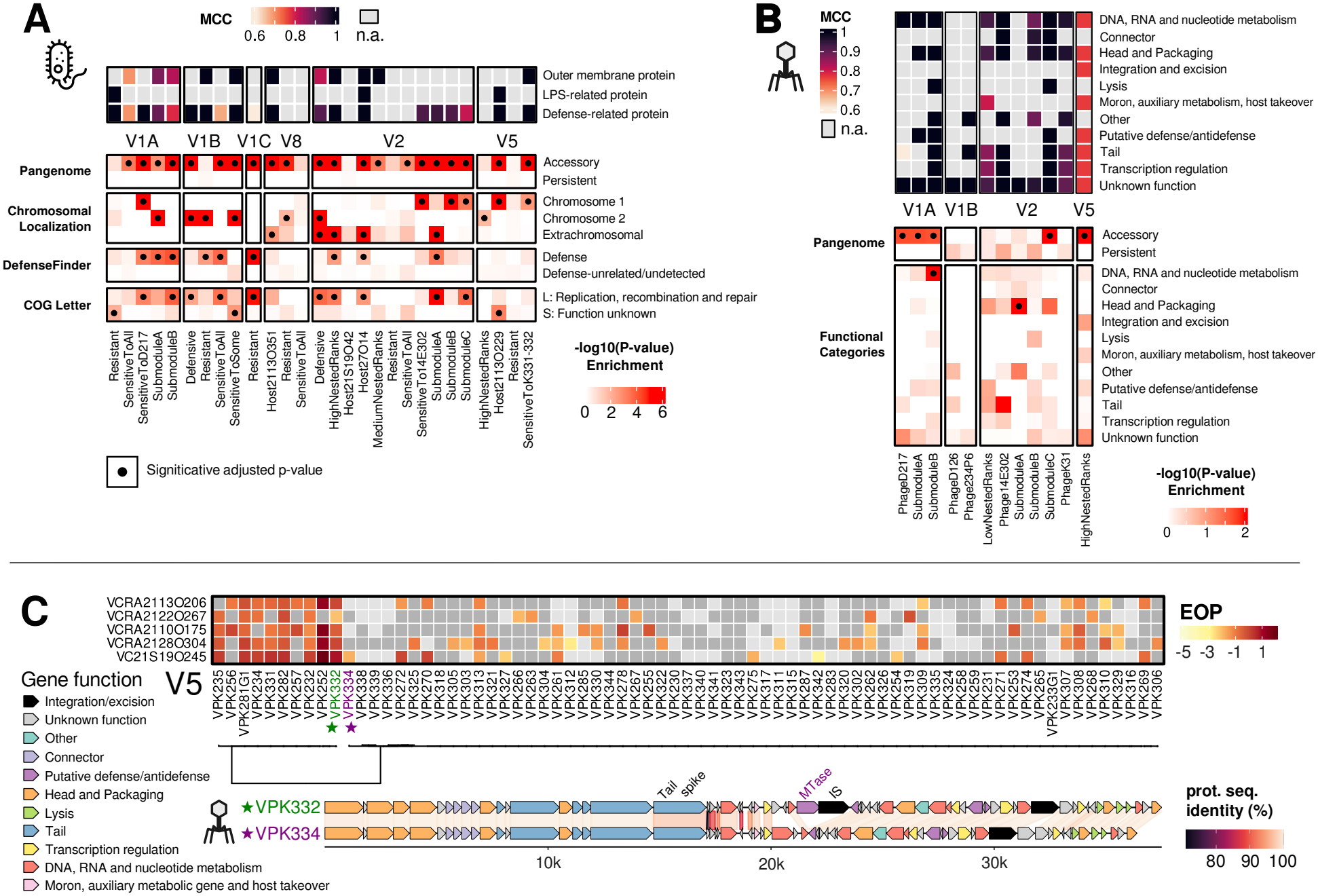
Meta-analysis of genetic determinants underlying phage-bacteria interaction profiles. **A**. Results for host interaction profiles. Each column corresponds to a specific interaction profile within a matrix, representing a group of bacteria sharing similar susceptibility or infection patterns. The top heatmap displays the absolute MCC score of the best genetic determinant for each key functional category. A score of 1 indicates that the determinant is present in all genomes within the interaction profile and absent from all other genomes in the population (or vice versa). The bottom heatmap shows gene family set enrichment for the families containing the top genetic determinants, defined as the foreground (all gene families of the pangenome of the matrix defined as background). Enrichment is expressed as p-values for each term (e.g., *L: Replication, recombination and repair*) within each functional vocabulary (e.g., *COG Letter*). Black dots indicate terms with statistically significant adjusted p-values after multiple testing correction (p < 0.05). **B**. Results for phage interaction profiles. **C**. The two clades of phage-plasmids identified in matrix V5 and their infection specificity, illustrated by a synteny comparison between representative members of the two clades.

Phage hits within groups of infection profiles were also frequently associated with accessory genes (although less ubiquitously, **Figure 4B**). The MCC-based ranking of phage hits revealed the highest scores among the “DNA, RNA, and nucleotide metabolism” functional category and among the genes of unknown function, suggesting that many functions involved with variation in phage-bacteria interactions remain to be experimentally characterized (**Figure 4B**).

Functions encoded in MGEs often impact host susceptibility to phage^22^. For instance, in matrix V2, which includes 13 bacterial and 6 viral interaction profiles, recombination within MGEs or integration of novel MGEs shape the variations in infection profiles (**Figure S10**). Recombination events within a prophage (**Figure S10B**) and an integrative conjugative element (ICE) (**Figure S10B**) correlate with the global structure of the matrix (**Figure S10B**), while events of integration/loss of genomic islands encoding defense systems (e.g. one harboring Zorya, Radar and Restriction-Modification systems) are associated with specific bacterial interaction profiles (**Figure S10D**). Similar associations were observed in phage, where recombination at three loci rich in unknown function genes was associated with differences between the viral infection profiles of V2 (**Figure S10C**). In matrix V5, the integration of a putative anti-defense DNA methyltransferase through the likely action of a neighboring transposase in one of the two phage-plasmid clades is associated with increased infection efficiency in specific hosts (**Figure 4C**). These associations point to MGEs’ turnover and homologous recombination as drivers of infection-profile diversification

### Genetic changes associated with modular and nested interaction structures

To investigate the genetic changes associated with contrasting interaction structures, we examined V1A and V1B, two matrices involving the same clade of very similar bacterial isolates where variation in infection profiles are mostly associated with post-adsorption barriers but displaying predominantly modular and nested structures, respectively.

Matrix V1A results from the interactions with two groups of related phages that define the two main interaction modules. Bacteria in module A (“A” rectangles, **Figure 5A**) are resistant to module B phages (“b” rectangles) and are associated with the presence of an integrative mobilizable element (IME) encoding defense genes, including a type III restriction-modification system (“A” circle, **Figure 5B, Table S9**). This region, termed R2 in our previous study, was shown to provide protection against the module B phages that could be tested at the time^9^. Conversely, bacteria in module B (“B” rectangles, **Figure 5A**) have a specific genomic island containing several defense systems, (“B” circle, **Figure 5B, Table S9**), including a BREX system that might provide protection against module A phages. These phages (“a” rectangles, **Figure 5A**) have a unique ancestral genomic island (“a” circle, **Figure 5C, Table S9**) with two genes encoding a thymidylate synthase system (converting dUMP to dTMP) which might protect from host-induced disruption of nucleotide pools^34^). Phages in module B (“b” rectangles, **Figure 5A**) have lost the ancestral genomic island with the thymidylate synthase system by recombination, as inferred by Gubbins, and acquired new unknown function genes in the process which may have contributed to shift their host range (**Figure 5C, Table S9**). Seven bacterial isolates (“C” rectangles, **Figure 5A**) harbor a unique genomic island encoding two restriction-modification systems (“C” circle, **Figure 5B, Table S9**), which may confer resistance to both “a” and “b” phages. In contrast, they are particularly susceptible to phage VPD217, which differs from its closest relative phage VP234P8 by only four SNPs, of which the only non-synonymous one is in the exonuclease gene *rdgC* (**Figure 5D**). This suggests that even a single amino-acid substitution can be sufficient to drive a complete shift in host range. Only one host is resistant to all phages (“R” rectangle, **Figure 5A**). It shows a specific deletion at the end of the gene encoding the LPS O-acetyltransferase WbbJ protein (“R” circle, **Figure 5B, Table S9**), which replaces the C-terminal sequence “KQWLKVH” with “SNG” and may explain the observed blockage of phage adsorption. Independently, a spontaneous resistant mutant carried a mutation in *rffH*, encoding a dTDP-glucose pyrophosphorylase involved in LPS biosynthesis. Targeted deletion of rffH confirmed its role in infection (**Figure S11**), supporting the involvement of LPS biosynthesis in susceptibility to these phages. Together, our observations associate the modular structure of V1A with differences in defense-related genomic regions in both partners, alongside variation affecting adsorption.

**Figure 5.**
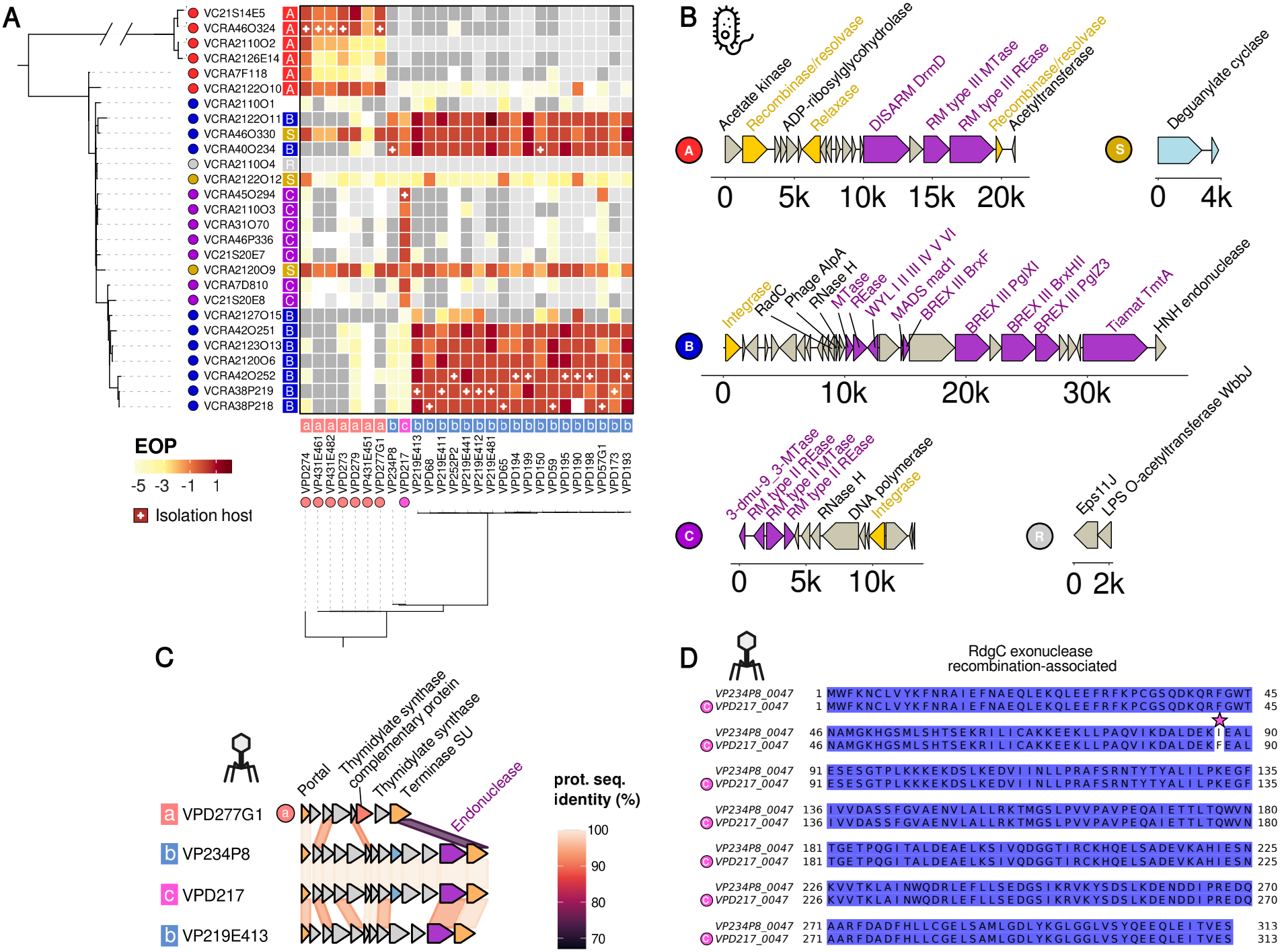
Genetic and evolutionary bases of a modular phage–bacteria interaction matrix. **A.** The EOP interaction matrix V1A. Light grey cells indicate phage insensitivity, whereas dark grey cells represent interactions in which the host is impaired but no viable phage progeny is produced. Rows correspond to bacterial hosts and columns to phages, both ordered according to their core-genome phylogenies. The different groups of interaction profiles for bacteria and phages are highlighted by colored rectangles with a letter as label in the left and bottom margins, respectively. Module A is composed of “A” bacteria and “a” phages. Module B is composed of “B” bacteria and “b” phages. Within each phage column, a crossed cell marks the host used for phage isolation. **B.** The genetic determinant best explaining each host interaction profile is shown on the right, indicated by a colored circle and a letter matching the corresponding profile. These markers are mapped onto the host phylogeny to visualize their distribution across the population. Identified defense genes are shown in pink, and integrases, recombinases, and relaxases in yellow. **C**. The synteny plot illustrates the recombination spot in phage genomes associated with phage host-range shifts: light red links connect orthologous proteins with 100% identity, whereas progressively darker red indicates recombination events with lower amino-acid identity (absence of links denotes no detected orthology). **D.** A single amino-acid substitution distinguishes VPD217 from its sister phage VP234P8. The multiple sequence alignment of the RdgC protein highlights this mutation, which likely underlies the observed host-range shift between the two phages.

The nested matrix V1B contains four groups of interaction profiles from the perspective of the hosts (**Figure 6A**): the fully insensitive (“R” rectangles), the resistant but impaired (“I” rectangles), the sensitive to all phages (“S” rectangle), and the sensitive to a common subset of phages (“M” rectangles). The group of insensitive hosts seems more divergent and basal in the bacterial tree, but this is only because of homologous recombination events in core genes as revealed by the comparison of recombination-corrected and uncorrected phylogenetic trees (**Figure S12**). One recombination event affected the gene encoding the TraF outer membrane protein (**Figure 6B, Table S9**). Deletion of *traF* abolished infection, and allele swapping experiments confirmed that the recombined allele confers phage resistance, while the alternative allele allows phage adsorption (**Figure S11**). The isolates in which phages adsorb but fail to replicate have a specific genomic island harboring a radar like defense system (“I” circle, **Figure 6C, S12, Table S9**) which we experimentally confirmed as conferring intracellular resistance to phages^9^. The hosts that are susceptible to only a fraction of phages have a specific genomic island encoding a restriction endonuclease and an AbiV protein (“I” circle, **Figure 6C, Table S9**). Concurrently, there are two main subpopulations of phages differing in host range. The two groups of phages are completely intermingled in the phage phylogeny, consistent with the observed low phylogenetic inertia and explaining the differences when clustering by phylogeny or infection efficiency (**Figure 3A, S2**). This provides a striking example of how the host range can rapidly evolve multiple times to converge on two sets of bacterial isolates. This extended range is associated with the accumulation of SNPs at the end of the DNA polymerase gene, where we identified 15 independent events of recombination (GWAS in **Figure 6D**). The other SNPs associated with broader host range were localized in five genes, including a deoxynucleoside monophosphate kinase and a thymidylate synthase which may intervene in anti-defense mechanisms linked to the activation or inhibition of nucleotide pools^34,35^, and a portal protein which may also allow to escape bacterial defense systems^36^ (**Figure 6D**). These results suggest that nestedness in this matrix results from recurrent events of diversification of targets to defense systems.

**Figure 6.**
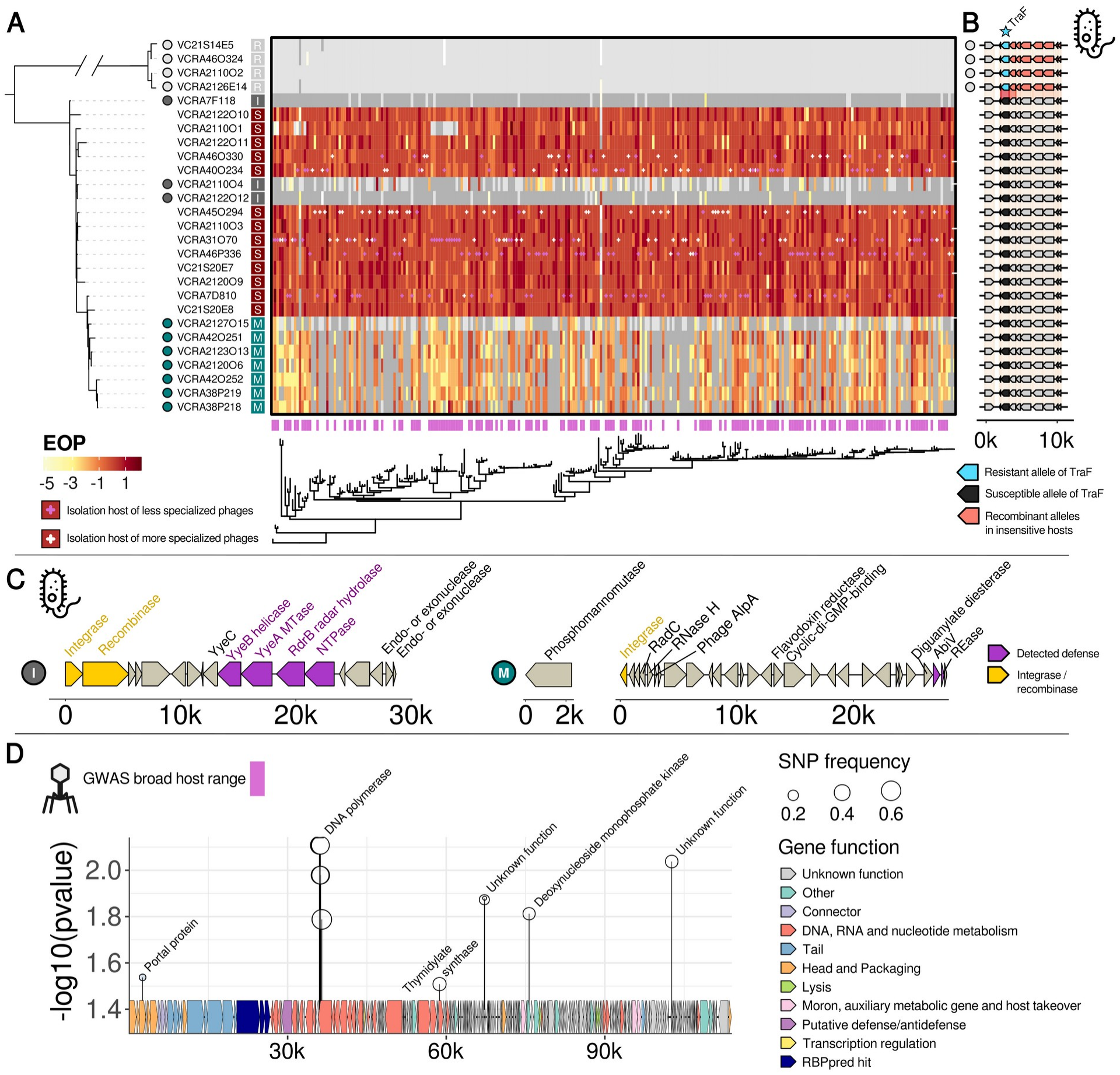
Genetic and evolutionary bases of a nested phage-bacteria interaction matrix. **A.** The EOP interaction matrix V1B. In columns corresponding to phages annotated in pink (broader host range), a pink cross marks the isolation host. In columns corresponding to phages shown in white (narrower host range), a white cross marks the isolation host. **B.** Synteny plot highlighting a recombination hotspot in the host genomes that results in allele swapping of the *TraF* receptor, which is required for phage adsorption. The blue *TraF* gene denotes the experimentally-confirmed resistant allele, whereas the black *TraF* gene denotes the sensitive allele. **C.** Genetic determinants that best explain each host profile are displayed using the same coding scheme as in Figure 5. The dark grey genomic island is experimentally confirmed to provide defense. **D.** Genome-wide association study (GWAS) identifying the most significant SNPs associated with phages exhibiting a broader host range. Each dot represents a SNP, with its size proportional to its prevalence in the population (up to 60%). The y-axis shows the −log10(p-value) of each SNP. A vertical line connects each SNP to its corresponding gene in the reference genome. Genes are colored according to their functional category (see legend on the right).

The comparison of V1A and V1B links contrasting interaction architectures within the same bacterial clade to distinct patterns of genomic diversification. In V1A, differences in defense and putative anti-defense regions distinguish largely separate interaction submodules. In V1B, recurrent recombination is associated with a broader host range in phages distributed across the phylogeny, producing overlapping, nested host ranges. These examples connect network structure to the distribution and evolutionary history of genetic variation in both partners.

## Discussion

Dense sampling within previously identified interaction modules revealed extensive variation in infection profiles among closely related bacteria and phages. The broad correspondence between bacterial clades and phage genera, previously associated with adsorption specificity, thus conceals distinct fine-scale interaction architectures. These range from modular to nested, with some matrices combining both properties. By placing quantitative infection profiles in the phylogenetic and genomic context of both partners, we linked this variation to changes in receptor alleles, defense and putative anti-defense repertoires, and recombination in conserved phage genes. Together, these findings reveal multiple genetic routes through which resistance and host range can diversify within natural populations.

At this finer resolution, adsorption specificity remains important but does not consistently account for most variation in infection outcomes. Post-adsorption barriers were more strongly associated with infection patterns in three of the six matrices, and differences in bacterial defense systems were associated with differences in susceptibility. Genomic analyses implicated MGE’s turnover and homologous recombination in the diversification of these interactions by replacing receptor alleles or altering phage proteins involved in overcoming intracellular defenses. This extends the perspective provided by clonal laboratory experiments, in which resistance often arises through mutations that modify or inactivate receptors^10,12,14^. Among the natural isolates examined here, receptor-associated differences included allelic replacement rather than complete receptor loss. Such replacements could alter phage recognition while preserving receptor functions important in the natural environment. Natural populations have thus access to a broad range of solutions to resistance and infection, including combining existing alleles and acquiring novel functions by horizontal gene transfer.

The comparison of matrices V1A and V1B illustrates how genetic changes are associated with contrasting network architectures within the same bacterial clade. In V1A, differences in bacterial defense islands and phage genomic regions distinguish largely separate interaction submodules. Their correspondence with the phage phylogeny is consistent with the inheritance of distinct infection capacities within phage lineages. In V1B, by contrast, phages with narrow and broad host ranges are interspersed across the phylogeny, and broader host range is associated with recurrent recombination, particularly near the end of the DNA polymerase gene. This pattern suggests repeated changes in infection capacity that generate overlapping, nested host ranges. Diversification of homologous phage regions has also been associated with escape from bacterial defenses in other systems^37,38^. These examples show why modularity and nestedness are most informative when interpreted alongside evolutionary history: similar infection capacities may be inherited within lineages or recur in different branches of the phylogeny. The resulting interaction architectures therefore reflect both the nature of genetic changes and their distribution across bacterial and phage lineages.

Incorporating quantitative infection efficiency preserved the network structures recovered by binarization, but distinguished efficient interactions from infections occurring at much lower efficiencies. Such weak interactions extend beyond the hosts supporting efficient plaque formation and could provide opportunities for subsequent adaptation, although our data do not establish the direction of host range evolution. Quantification also allowed us to examine a potential trade-off between host range breadth and infection efficiency. In the three matrices analysed, broader host range was associated with lower average infection efficiency, but we detected no reduction of the latter on hosts shared with specialist phages. The lower average infection efficiency instead reflected poorer infection of the additional hosts. Thus, broader host range did not entail a detectable cost on shared hosts under our assay conditions. The persistence of specialists may consequently depend on other traits, including particle survival, infection kinetics, or performance under environmental conditions not captured by plaque assays. These findings emphasize that network topology and infection efficiency describe complementary aspects of phage-bacteria interactions.

The contrast between pooled and within-module analyses revealed unexpected differences in temporal patterns. Contemporary phage-host pairs showed a higher frequency of productive interactions in the pooled dataset, but this association was not detected within individual modules or their substructures. Thus, the temporal signal observed at the species level did not translate into detectable contemporary adaptation among closely related partners. The pooled signal may thus reflect turnover in the composition of interacting lineages rather than adaptation within them. Within-module adaptation might occur at temporal scales not resolved by our sampling interval of two to three days. Distinguishing these possibilities will help clarify how community-level temporal patterns relate to evolutionary changes within interaction modules.

Our analyses identify numerous phage genes potentially involved in overcoming bacterial defenses. Further work will be needed to systematically test these associations experimentally. Whereas laboratory escape mutants can reveal changes in defense targets or triggers, variation among natural isolates also provides access to candidate anti-defense factors through gene acquisition and recombination. These candidates, many of unknown function, offer a resource for exploring the diversity of phage counter-defense strategies. Nevertheless, plaque assays nevertheless are limited in their ability to capture phage-bacteria interactions. This is especially relevant for the temperate phage-plasmids in V5, for which explicit measurements of lysogenization and its consequences will be needed to distinguish alternative infection outcomes. Together, our results connect quantitative variation in infection phenotypes to genetic changes and the evolutionary histories of both partners. Broad interaction modules thus encompass ongoing diversification of resistance and infection capacities, with multiple genetic routes contributing to distinct interaction architectures within natural microbial populations.

## Materials and methods

### Sampling, isolation, phage infection efficiency

Phage and bacterial sampling, isolation, and storage are described in Liang et al.^27^. High-titer phage stocks were prepared by confluent lysis in agar overlays and stored at 4°C, as previously described. Stock titers were regularly determined on the reference host, defined as the bacterial strain used for phage isolation and propagation. Infection efficiency was assessed by spotting 5 µL of tenfold serial dilutions of each phage stock onto bacterial lawns on Marine agar using an electronic multichannel pipette. Plates were incubated at room temperature, and plaque formation was assessed after 24 h. Efficiency of plating (EOP) was calculated as the ratio of the phage titer on the tested strain to its titer on the reference host.

### Molecular biology

All plasmids and bacterial strains used or constructed in this study are listed in Tables S10. *Vibrio crassostreae* isolates were grown in Marine broth (MB) or Lysogenic Broth (LB) supplemented with 0.5 M NaCl at room temperature. *E. coli* strains were grown in LB at 37°C. When required, media were supplemented with chloramphenicol (Cm; 5 µg/mL for *V. crassostreae* and 25 µg/mL for *E. coli*), thymidine (0.3 mM), or diaminopimelate (0.3 mM). The P_BAD promoter was induced with 0.2% L-arabinose and repressed with 1% D-glucose. Conjugation between *E. coli* and *V. crassostreae* was performed at 30°C as previously described^39^.

Cloning was performed with Gibson Assembly (New England Biolabs, NEB) or by T4 ligation (New England Biolabs, NEB), with all constructs confirmed by Sanger sequencing. Gene inactivation was achieved using two methods: 1) Gene deletion was performed by cloning flanking regions into the pSW7848T suicide plasmid^40^, allowing selection of mutants via PBAD -ccdB regulated integration and elimination steps, confirmed by PCR^39^; 2) An internal region of the target gene was cloned into pSW23T^41^, and single crossover integration was used for inactivation. For complementation, target genes or a gfp control were cloned under the PLAC promoter in a PMRB based vector ^42^ and introduced into mutants by conjugation.

### Genome sequencing and annotation

Phage and bacterial sequencing and assembling are described in Liang et al.^27^. Bacterial genomes were annotated with *Prokka* v1.14.16 (CDS predicted with *Prodigal*) and phage genomes with *Pharokka* v1.2.0 (CDS predicted with *PHANOTATE*)^43–46^. Annotations and PHROG assignments in phage genomes were further augmented using three complementary tools : *HHblits_omp* v3.3.0 using the EnVhogDB of HMMs as queries, *VPF-PLM* and *phold* v0.2.1^47–50^. Predicted proteins from both bacterial and viral genomes were clustered into groups of identical sequences using *CD-HIT* v4.8.1^51^. Cellular localization (e.g., cytoplasmic, outer membrane) and functional annotation (e.g., GO terms and KEGG BRITE categories) of representative proteins from clusters of identical sequences were predicted using PSORTb v3.0 (command-line version, with the --negative option for Gram-negative bacteria) and eggNOG-mapper v2.1.12 (default parameters), respectively^52,53^. Annotations of the representative proteins were propagated to the identical proteins within the cluster. LPS and EPS-related genes were extracted using the GO term ‘GO:0009103’ (LPS biosynthetic process) and KEGG term ‘ko00540’ (LPS biosynthesis pathway) from *eggNOG-mapper* output, and by searching the case insensitive expressions ‘LPS’, ‘Lipopolysaccharide’, ‘EPS’, ‘Exopolysaccharide’ and ‘Lpt[ABCDEFG]’ in the prokka annotations. Defense genes and systems were identified based on the hits returned by the HMM search subprocess of *DefenseFinder* v1.3.0 in two independent runs: one sensitive (--no-cut-ga option) and the other specific (default parameters)^54^. The same strategy was applied to antidefense genes and systems, using DefenseFinder with the --antidefensefinder-only option^55^.

### Pangenome gene families

Pangenome gene families in the 605 *V. crassostreae* bacterial genomes were defined as MMSeqs2 clusters at 80% identity and 80% mutual length coverage using *PanACoTA* v1.4.1^56,57^. Phage genomes were clustered into genera using *VIRIDIC* v1.0r3.6 with default settings^58^. Within each genus, pangenome gene families were defined as orthologous groups of genes. Specifically, best-bidirectional hits (BBHs) were first identified from an all-versus-all comparison of phage proteomes within a genus using *MMseqs2* v15-6f452 at maximal sensitivity (option -s 7.5), with an amino-acid identity cutoff of >30% and an alignment coverage of >60% of the length of the shortest protein. Orthologous groups were further defined as connected components in the resulting BBH network.

### Pairwise divergence between genomes

As bacterial genomes belonged to the same species, pairwise divergence was assessed using average nucleotide identity (ANI) calculated with *fastANI* v1.33 under default parameters^59^. Within each phage genus, pairwise similarity was calculated using weighted Gene Repertoire Relatedness (wGRR), a metric better suited to divergence beyond the species level. Pairwise wGRRs were derived from the previously-defined BBHs using *GRIS* v2.0.2 (https://gitlab.pasteur.fr/jgugliel/gris).

### Maximum likelihood core genome phylogenies

Among all pangenome gene families defined above, only single-copy gene families present in >99% of the bacterial genomes and in 100% of the phage genomes were used to infer core genomes phylogenies. This corresponded to 2879 gene family markers for the host phylogeny, and 60, 185, 70, 52, 69 and 61 markers for phages from matrices V1A, V1B, V1C, V8, V2 and V5, respectively. For bacteria, since the isolates are within the same species (>95% ANI), the phylogeny was inferred at the DNA level from the concatenated alignment of all marker gene sets (protein MSA inferred with MAFFT v7.505 with the --localpair and --maxiterate 1000 options for high accuracy, converted to CDS alignment using amino-acid to codon mapping^60^) with *IQ-TREE* v2.2.2.6^61^, employing 1000 ultrafast bootstraps and the GTR+F+I+G4 model of nucleotide substitution, which was assessed as the best fit according to the Bayesian Information Criterion (BIC). For phage genera, phylogenies were inferred at the protein level with IQ-TREE v2.2.2.6 with the concatenated alignment of the protein markers (same parameters of MAFFT as above), 1000 bootstraps and the best model of amino-acid substitution as assessed by BIC. The root of the bacterial tree was known from a previous work in which *Vibrio gigantis* served as the outgroup^9^.

### Homologous recombination events

For each phylogeny, a concatenated MSA of CDSs was generated by converting the aforementioned single-copy core protein MSAs into corresponding CDS alignments and arranging them according to the gene order of the most complete and longest genome in each phylogeny. For genes located on the minus (“−”) strand of the reference genome, the CDS alignments were reverse-complemented prior to concatenation. Then, *Gubbins* v3.3.0 was run with default parameters using the concatenated MSA of core CDSs as input and the previously inferred core genome phylogeny as the starting tree to infer recombination events in core genes at nodes of the predicted recombination-free phylogeny^62^. For hosts, Gubbins was only run on members of a given clade and an outgroup, not the entire host phylogeny.

### Ecological structures of the interaction matrices

For each matrix, matrix-level ecological indices were computed with the *networklevel* function of the *bipartite* R package v2.21 on the EOP normalized quantitative matrices^63^. To test the significance of the ‘weighted nestedness’ (WINE^64^) and ‘modularity’ (Newman’s Q^65^) indices in input matrices, 100 null matrices of the same size were generated under each of the N, C1, R1, B, S, C2 and R2 null models with the *permatfull* function of the *bipartite* package (fixedmar option set to “none”, “columns”, “rows”, “both”, “none”, “columns”, “rows” and shuffle option set to “both”, “both”, “both”, “both”, “samp”, “samp”, “samp” for N, C1, R1, B, S, C2 and R2, respectively) (see^66^ for details). Nestedness and modularity values were then computed on each null matrix. Under a given null model, nestedness or modularity can be considered significant if the measured value on the real matrix is higher than in 95 of the 100 null matrices generated with this model. To be very conservative, we considered the nestedness and modularity values of our 6 interaction matrices as significant only if they were either higher or lower than those obtained in 95% of the corresponding null matrices in each of the seven models.

### Host range variation in matrices

For each matrix, individual-level ecological indices were computed with the *specieslevel* function of the *bipartite* package. The degree of specialism of each individual phage and each individual host was given by the Paired Difference Index (PDI), as recommended for phages-bacteria interactions^32^.

To determine whether variation in phage infection success is more strongly associated with variation in adsorption failures or in post-adsorption replication failures, we constructed three distance matrices of phages. First, a “host range” distance matrix between phages (euclidean distances) was derived from the binary matrix where positive PFU/mL values were converted to 1 and both resistant and “impaired but resistant” outcomes to 0. Second, a “replication failure” matrix was derived from the binary matrix where “impaired but resistant” outcomes were coded as 1 and all other outcomes as 0. Third, an “adsorption failure” distance matrix was derived from the binary matrix in which resistant outcomes are coded as 1 and all other outcomes as 0. Pairwise distance correlation and covariance between these 3 matrices were then calculated using the *dcor.test* function from the *energy* R package (v1.7-12, https://CRAN.R-project.org/package=energy).

To assess the association between interaction profile similarity and the number of distinct defense systems (as inferred by defense-finder) shared within each host pair, we first calculated profile similarity as the Spearman correlation using only phages capable of adsorbing to both host genomes. Two defense systems were considered shared if all their components in both genomes belonged to the same protein clusters, defined at 80% sequence identity. We then assessed the association between interaction profile similarity and the number of shared defense systems across all host pairs using a partial Spearman correlation, controlling for patristic distances calculated from the recombination-free phylogeny. This analysis was performed using the *partial.Spearman* function from the *PResiduals* R package (v1.0-2; https://CRAN.R-project.org/package=PResiduals).

To assess the strength of association between qualitative factors across phages (*e.g.*, isolation year or month) and variation in host range, we performed PERMANOVA tests using the *adonis2* function from the *vegan* R package (v2.6-10, https://CRAN.R-project.org/package=vegan), with the distance matrix between phages derived from the host range binary matrix as the response and the factor of interest as the explanatory variable.

To assess the extent to which phage phylogeny explains variation in infection efficiency across phages on a given host, we estimated Pagel’s λ for each host using the *phylosig* function from the *phytools* R package (v2.4-4, https://CRAN.R-project.org/package=phytools), with the phage phylogeny and the infection efficiency values on the assessed host as inputs.

To assess trade-offs between host range and infection efficiency on shared hosts, the EOP matrices were clustered using hierarchical clustering ( *hclust*) with Manhattan distance and the Ward.D2 linkage method. Phages were subsequently partitioned into “narrow host range” and “broad host range” groups based on the resulting dendrogram and based on a common set of hosts they both infect. For each phage, mean normalized infection efficiency was calculated across hosts shared between the two groups. Differences between the resulting distributions, i.e. between infection efficiency in the two groups, were tested using the *wilcoxon.test* R function.

### Genetic variants calling

Within a population of either bacteria or phages within each matrix, we described the genetic diversity at two levels : the presence/absence of a pangenome gene family (see above), the presence/absence of DNA variants (unitigs). In our case, a unitig was defined as every non branching path in the DeBruijn graph of overlapping kmers of size k=31. Unitigs were called with *unitig-caller* v1.3.0^67^.

### Genetic determinants of infection profiles

We defined infection profile groups for each matrix using a clustering of the matrices with the Bray Curtis distance and the Ward.D2 clustering algorithm (Supplementary File). Bacteria within the same group display similar susceptibility patterns to the set of phages, whereas phages within the same group exhibit similar interaction outcomes across hosts. Infection profile groups were generally small (fewer than 20 genomes, and in some cases consisting of a single genome). As a result, microbial GWAS approaches to assess the association of genetic variants to a given profile were not applicable in all but one case (see below). Instead, we ranked the unitigs and accessory gene families (defined as MMSeqs clusters at 80% identity for bacteria and groups of best bi directional hits for phages) that best explained each profile with the Matthews Correlation Coefficient (MCC), contrasting the bipartition of genomes based on the presence/absence of each unitig or gene family with the phenotypic binary classification of genomes. MCC is well suited to evaluating binary classifications with imbalanced classes, as is the case in our dataset, where some infection profiles may be represented by only a few focal genomes in a large clade. MCC ranges from -1, indicating that a unitig/gene family is absent from all focal genomes but present in all others, to 1, indicating that it is present in all focal genomes and absent from all others. A MCC of 0 indicates random associations. To be conservative, we retained only unitigs/gene families with an absolute MCC > 0.6. For each infection profile, any retained unitig was mapped to a representative genome in which it is present using the default parameters of bwa mem (v0.7.17-r1188) ^68^. The resulting SAM file was then intersected with the corresponding genome GFF annotation to identify the genes and intergenic regions to which the unitigs mapped.

### Genome Wide Association Study for phages from matrix A2

Matrix A2 consists of 275 phages, of which 163 exhibit the broad host range trait. This sample and population size allowed us to conduct a GWAS to identify genetic variants linked to this phenotype. GWAS was initially performed with *pyseer v1.3.11* using unitigs and a linear mixed model incorporating the phage phylogenetic distances, as recommended for microbial genomes^69^. Since all top-associated unitigs mapped to core genes and the phages were largely collinear, we repeated the analysis using SNPs to increase statistical power and to output a classical Manhattan plot. We selected a reference genome and used *Snippy* v4.6.0 to call SNPs for each genome in the population against this reference, resulting in 274 variant call sets (https://github.com/tseemann/snippy). We merged all 274 resulting VCF files into one file using the commandline *bcftools merge -m none -0 -o z Vibrio_phage*/snps.vcf.gz > merged.vcf.gz* followed by the commandline *bcftools norm -m merged.vcf > merged.normalized.vcf*^70^. Pyseer was then run on this dataset using a linear mixed model that accounts for the phage phylogeny. We excluded SNPs flagged as “bad chi-square” (i.e., cases where the chi-square test was invalid due to extremely high effect sizes or low allele frequencies) and filtered out SNPs with an allele frequency < 0.1. This filtering retained only the most significant associations in terms of p-value (corresponding to a p-value threshold of 0.03).

### Gene set enrichment analysis

For each interaction profile, we retrieved only the best hits (higher than the maximum absolute MCC - 0.1). We chose to define these best hits based on scores rather than ranks or distribution (e.g. top 10 or top 100 genes, or above the 90th percentile) to be sure that they all have similar predictive power. To determine whether the top determinants (foreground) were enriched for specific biological functions relative to the gene pool of the pangenome (background), we performed a gene set enrichment analysis. For each interaction profile, the foreground consisted of the families corresponding to the best unitigs and best families. The background comprised all families in the population pangenome (all host genomes or all phage genomes of the matrix). Each family in the population was annotated with Terms (e.g., Cytoplasmic) organized within Vocabularies (e.g., Cellular Localization). For each vocabulary, we performed the enrichment analysis using the *gp.enrichr* function from the *gseapy* Python package (v1.1.10), supplying the foreground family list to the *gene_list* parameter and a dictionary mapping each term to the corresponding list of families (ensuring that all background families were included in the dictionary) to the *gene_sets* parameter^71^.

### Assignments of contigs to chromosomes of *V. crassostreae*

To distinguish chromosome 1, chromosome 2, and plasmids, and assign draft-genome contigs to their corresponding replicons, we generated PacBio assemblies for 20 genomes representative of the genetic diversity of *V. crassostreae* strains^27^. We constructed a species-wide pangenome using PanACoTA.1.4.1-dev3^56^ with default parameters and an 80% sequence identity threshold, including all 605 draft genomes and the 20 PacBio assemblies. The resulting pangenome comprised 25,065 gene families (famIDs), of which 3,741 were classified as persistent using the corepers module (-X option), with a presence threshold of 90%. To establish a reference order of persistent genes, we extracted the corresponding data for the 20 PacBio genomes, retaining the original famIDs. We constructed a graph in which nodes represented persistent gene families and edges connected consecutive families in the persistent genomes. Edges were weighted by the proportion of genomes in which each adjacency occurred. The most parsimonious gene order was inferred by retaining only edges supported by more than 50% of the 20 PacBio genomes. The resulting graph consisted of four paths representing conserved orders of persistent gene families within species: three linear paths containing 2,186, 53, and 283 genes, respectively, and one circular path containing 1,219 genes. Based on their organization in the PacBio assemblies, paths 1–3 were assigned to chromosome 1 and path 4 to chromosome 2. Repeating the analysis with all 605 genomes yielded 26 shorter paths, all corresponding to portions of these four reference paths, indicating that genome fragmentation affected path length but not the overall gene order. We then used the reference order to assign persistent gene families to their respective chromosomes and relative positions, transferring these assignments to draft genomes based on shared famIDs. Contigs containing persistent genes assigned exclusively to one chromosome were classified accordingly; those containing genes assigned to both chromosomes were considered ambiguous, while contigs lacking protein-coding or informative persistent genes remained unassigned. To avoid ambiguous assignments, duplicated gene occurrences within genomes were excluded (less than 0.1% of all proteins).

### Analysis of the variants explaining interaction matrices

For each interaction matrix, we systematically analyzed the best scoring (highest absolute MCC) determinants underlying each interaction profile (**Table S7**). These determinants were often connected through genetic linkage, and we displayed their genomic context with the gggenomes R package version 1.1.2. We then mapped these determinants to the genomes in which they are found on the host or phage phylogenies (**Figure 4-6, S10**).

## Supporting information

TableS1_interactions

TableS2_trees

TableS3_ecological_indices

TableS4_tests

TableS5_significance_modularity_nestedness

TableS6_interaction_profiles

TableS7_ranked_determinants

TableS8_GSEA

TableS9_main_figures_determinants

TableS10_experimental_genetics

## Author Contributions

F.L.R. and E.P.C.R. conceived the study. F.L.R and E.P.C.R. supervised the project. F.L.R. and E.P.C.R. secured funding. C.L., P.D., M.L., C.D., K.C. conducted the experiments. C.B. performed the matrix and genome analyses. M.T. assigned the contigs to chromosomes. C.B., E.P.C.R. and F.L.R. analyzed the data. C.B., E.P.C.R and F.L.R. wrote the manuscript. All authors read and approved the manuscript.

## Acknowledgements

This work was supported by funding from the European Research Council (ERC) under the European Union’s Horizon 2020 research and innovation program (grant agreement No. 884988, Advanced ERC Dynamic), the Canada Excellence Research Chairs Program (CERC-2022-00051), and the Fonds de recherche du Québec – Nature et technologies (FRQ-NT, Fonds des leaders John-R.-Evans, grant 44584) awarded to FLR. Substantial support was provided by the Agence Nationale de la Recherche (ANR-20-CE35-0014 “RESISTE”) and the Fonds UdeM-Pasteur pour la découverte de nouveaux antibiotiques et antibactériens, a philanthropic fund at the Courtois Institute in Biomedical Innovation, Faculty of Medicine, University of Montreal to EPCR and FLR.

## References

1. Koskella, B. & Brockhurst, M. A. Bacteria-phage coevolution as a driver of ecological and evolutionary processes in microbial communities. FEMS Microbiol. Rev. 38, 916–931 (2014).

2. Georjon, H. & Bernheim, A. The highly diverse antiphage defence systems of bacteria. Nat Rev Microbiol 21, 686–700 (2023).

3. Labrie, S. J., Samson, J. E. & Moineau, S. Bacteriophage resistance mechanisms. Nat. Rev. Microbiol. 8, 317–327 (2010).

4. Murtazalieva, K., Mu, A., Petrovskaya, A. & Finn, R. D. The growing repertoire of phage anti-defence systems. Trends Microbiol. 32, 1212–1228 (2024).

5. Zeng, Y. et al. Tail spike protein evolution enables phage Psm140 to target Salmonella ShdA and overcome host resistance. Poult. Sci. 105, 106791 (2026).

6. Weitz, J. S. et al. Phage-bacteria infection networks. Trends Microbiol. 21, 82–91 (2013).

7. Flores, C. O., Meyer, J. R., Valverde, S., Farr, L. & Weitz, J. S. Statistical structure of host-phage interactions. Proc. Natl. Acad. Sci. U. S. A. 108, E288–97 (2011).

8. Kauffman, K. M. et al. Resolving the structure of phage-bacteria interactions in the context of natural diversity. Nat. Commun. 13, 372 (2022).

9. Piel, D. et al. Phage-host coevolution in natural populations. Nat. Microbiol. 7, 1075–1086 (2022).

10. Borin, J. M. et al. Rapid bacteria-phage coevolution drives the emergence of multiscale networks. Science 382, 674–678 (2023).

11. Gurney, J. et al. Network structure and local adaptation in co-evolving bacteria-phage interactions. Mol. Ecol. 26, 1764–1777 (2017).

12. Gupta, A. et al. Leapfrog dynamics in phage-bacteria coevolution revealed by joint analysis of cross-infection phenotypes and whole genome sequencing. Ecol. Lett. 25, 876–888 (2022).

13. Buckling, A. & Rainey, P. B. Antagonistic coevolution between a bacterium and a bacteriophage. Proc. Biol. Sci. 269, 931–936 (2002).

14. Meyer, J. R. et al. Repeatability and contingency in the evolution of a key innovation in phage lambda. Science 335, 428–432 (2012).

15. Gómez, P. & Buckling, A. Bacteria-phage antagonistic coevolution in soil. Science 332, 106–109 (2011).

16. Blazanin, M. & Turner, P. E. Community context matters for bacteria-phage ecology and evolution. ISME J. 15, 3119–3128 (2021).

17. Meaden, S., Paszkiewicz, K. & Koskella, B. The cost of phage resistance in a plant pathogenic bacterium is context-dependent: BRIEF COMMUNICATION. Evolution 69, 1321–1328 (2015).

18. Chevallereau, A., Pons, B. J., van Houte, S. & Westra, E. R. Interactions between bacterial and phage communities in natural environments. Nat. Rev. Microbiol. 20, 49–62 (2022).

19. Hendrix, R. W., Smith, M. C., Burns, R. N., Ford, M. E. & Hatfull, G. F. Evolutionary relationships among diverse bacteriophages and prophages: all the world’s a phage. Proc. Natl. Acad. Sci. U. S. A. 96, 2192–2197 (1999).

20. Moura de Sousa, J. A., Pfeifer, E., Touchon, M. & Rocha, E. P. C. Causes and consequences of bacteriophage diversification via genetic exchanges across lifestyles and bacterial taxa. Mol. Biol. Evol. 38, 2497–2512 (2021).

21. Bernheim, A. & Sorek, R. The pan-immune system of bacteria: antiviral defence as a community resource. Nat. Rev. Microbiol. 18, 113–119 (2020).

22. Rocha, E. P. C. & Bikard, D. Microbial defenses against mobile genetic elements and viruses: Who defends whom from what? PLoS Biol. 20, e3001514 (2022).

23. Hussain, F. A. et al. Rapid evolutionary turnover of mobile genetic elements drives bacterial resistance to phages. Science 374, 488–492 (2021).

24. Le Roux, F. The ecology and evolution of microbial immune systems: a look on the wild vibrio side. Philos. Trans. R. Soc. Lond. B Biol. Sci. 380, 20240078 (2025).

25. Le Roux, F., Wegner, K. M. & Polz, M. F. Oysters and vibrios as a model for disease dynamics in wild animals. Trends Microbiol. 24, 568–580 (2016).

26. Bruto, M. et al. Vibrio crassostreae, a benign oyster colonizer turned into a pathogen after plasmid acquisition. ISME J. 11, 1043–1052 (2017).

27. Liang, J. et al. Complex temporal dynamics of phage-bacteria populations in an animal-associated marine system. Nat. Commun. 1–16 (2026).

28. Bernard, C. et al. Adaptive genomic plasticity in large-genome, broad-host-range vibrio phages. ISME J. wraf063 (2025).

29. Gaborieau, B. et al. Prediction of strain level phage-host interactions across the Escherichia genus using only genomic information. Nat. Microbiol. 9, 2847–2861 (2024).

30. Göller, P. C. et al. Multi-species host range of staphylococcal phages isolated from wastewater. Nat. Commun. 12, 6965 (2021).

31. Pagel, M. Inferring the historical patterns of biological evolution. Nature 401, 877–884 (1999).

32. Poisot, T., Canard, E., Mouquet, N. & Hochberg, M. E. A comparative study of ecological specialization estimators. Methods in Ecology and Evolution 3, 537–544 (2012).

33. Leggett, H. C., Buckling, A., Long, G. H. & Boots, M. Generalism and the evolution of parasite virulence. Trends Ecol. Evol. 28, 592–596 (2013).

34. Yamaguchi, S. et al. Nucleotide signals coordinate activation and inhibition of bacterial immunity. Nature 652, 978–985 (2026).

35. Zeng, Z. et al. Base-modified nucleotides mediate immune signaling in bacteria. Science 388, eads6055 (2025).

36. Gao, L. A. et al. Prokaryotic innate immunity through pattern recognition of conserved viral proteins. Science 377, eabm4096 (2022).

37. LeRoux, M. et al. The DarTG toxin-antitoxin system provides phage defence by ADP-ribosylating viral DNA. Nat. Microbiol. 7, 1028–1040 (2022).

38. Stokar-Avihail, A. et al. Discovery of phage determinants that confer sensitivity to bacterial immune systems. Cell 186, 1863–1876.e16 (2023).

39. Le Roux, F., Binesse, J., Saulnier, D. & Mazel, D. Construction of a Vibrio splendidus mutant lacking the metalloprotease gene vsm by use of a novel counterselectable suicide vector. Appl. Environ. Microbiol. 73, 777–784 (2007).

40. Val, M.-E., Skovgaard, O., Ducos-Galand, M., Bland, M. J. & Mazel, D. Genome engineering in Vibrio cholerae: a feasible approach to address biological issues. PLoS Genet. 8, e1002472 (2012).

41. Demarre, G. et al. A new family of mobilizable suicide plasmids based on broad host range R388 plasmid (IncW) and RP4 plasmid (IncPalpha) conjugative machineries and their cognate Escherichia coli host strains. Res. Microbiol. 156, 245–255 (2005).

42. Le Roux, F., Davis, B. M. & Waldor, M. K. Conserved small RNAs govern replication and incompatibility of a diverse new plasmid family from marine bacteria. Nucleic Acids Res. 39, 1004–1013 (2011).

43. Bouras, G. et al. Pharokka: a fast scalable bacteriophage annotation tool. Bioinformatics 39, btac776 (2023).

44. Seemann, T. Prokka: rapid prokaryotic genome annotation. Bioinformatics 30, 2068–2069 (2014).

45. Hyatt, D. et al. Prodigal: prokaryotic gene recognition and translation initiation site identification. BMC Bioinformatics 11, 119 (2010).

46. McNair, K., Zhou, C., Dinsdale, E. A., Souza, B. & Edwards, R. A. PHANOTATE: a novel approach to gene identification in phage genomes. Bioinformatics 35, 4537–4542 (2019).

47. Pérez-Bucio, R., Enault, F. & Galiez, C. EnVhogDB: an extended view of the viral protein families on Earth through a vast collection of HMM profiles. Peer Community J. 5, (2025).

48. Bouras, G. et al. Protein structure-informed bacteriophage genome annotation with Phold. Nucleic Acids Res. 54, gkaf1448 (2026).

49. Flamholz, Z. N., Biller, S. J. & Kelly, L. Large language models improve annotation of prokaryotic viral proteins. Nat. Microbiol. 9, 537–549 (2024).

50. Remmert, M., Biegert, A., Hauser, A. & Söding, J. HHblits: lightning-fast iterative protein sequence searching by HMM-HMM alignment. Nat. Methods 9, 173–175 (2011).

51. Li, W. & Godzik, A. Cd-hit: a fast program for clustering and comparing large sets of protein or nucleotide sequences. Bioinformatics 22, 1658–1659 (2006).

52. Cantalapiedra, C. P., Hernández-Plaza, A., Letunic, I., Bork, P. & Huerta-Cepas, J. EggNOG-mapper v2: Functional annotation, orthology assignments, and domain prediction at the metagenomic scale. Mol. Biol. Evol. 38, 5825–5829 (2021).

53. Yu, N. Y. et al. PSORTb 3.0: improved protein subcellular localization prediction with refined localization subcategories and predictive capabilities for all prokaryotes. Bioinformatics 26, 1608–1615 (2010).

54. Tesson, F. et al. Systematic and quantitative view of the antiviral arsenal of prokaryotes. Nat. Commun. 13, 2561 (2022).

55. Tesson, F. et al. Exploring the diversity of anti-defense systems across prokaryotes, phages and mobile genetic elements. Nucleic Acids Res. 53, gkae1171 (2025).

56. Perrin, A. & Rocha, E. P. C. PanACoTA: a modular tool for massive microbial comparative genomics. NAR Genom Bioinform 3, lqaa106 (2021).

57. Steinegger, M. & Söding, J. MMseqs2 enables sensitive protein sequence searching for the analysis of massive data sets. Nat. Biotechnol. 35, 1026–1028 (2017).

58. Moraru, C., Varsani, A. & Kropinski, A. M. VIRIDIC-A novel tool to calculate the intergenomic similarities of prokaryote-infecting viruses. Viruses 12, 1268 (2020).

59. Jain, C., Rodriguez-R, L. M., Phillippy, A. M., Konstantinidis, K. T. & Aluru, S. High throughput ANI analysis of 90K prokaryotic genomes reveals clear species boundaries. Nat. Commun. 9, 5114 (2018).

60. Katoh, K. & Standley, D. M. MAFFT multiple sequence alignment software version 7: improvements in performance and usability. Mol. Biol. Evol. 30, 772–780 (2013).

61. Minh, B. Q. et al. IQ-TREE 2: New Models and Efficient Methods for Phylogenetic Inference in the Genomic Era. Mol. Biol. Evol. 37, 1530–1534 (2020).

62. Croucher, N. J. et al. Rapid phylogenetic analysis of large samples of recombinant bacterial whole genome sequences using Gubbins. Nucleic Acids Res. 43, e15 (2015).

63. Dormann, C., Gruber, B. & Fründ, J. Introducing the bipartite Package: Analysing Ecological Networks. R News 8, 8–11 (2008).

64. Galeano, J., Pastor, J. M. & Iriondo, J. M. Weighted-Interaction Nestedness Estimator (WINE): A new estimator to calculate over frequency matrices. Environ. Model. Softw. 24, 1342–1346 (2009).

65. Newman, M. E. J. Modularity and community structure in networks. Proc. Natl. Acad. Sci. U. S. A. 103, 8577–8582 (2006).

66. Moury, B. et al. The quasi-universality of nestedness in the structure of quantitative plant-parasite interactions. Peer Community J. 1, 1–None (2021).

67. Holley, G. & Melsted, P. Bifrost: highly parallel construction and indexing of colored and compacted de Bruijn graphs. Genome Biol. 21, 249 (2020).

68. Li, H. Aligning sequence reads, clone sequences and assembly contigs with BWA-MEM. arXiv [q-bio.GN] (2013) doi:10.48550/arXiv.1303.3997.

69. Lees, J. A., Galardini, M., Bentley, S. D., Weiser, J. N. & Corander, J. Pyseer: A comprehensive tool for microbial pangenome-wide association studies. Bioinformatics 34, 4310–4312 (2018).

70. Danecek, P. et al. Twelve years of SAMtools and BCFtools. Gigascience 10, giab008 (2021).

71. Fang, Z., Liu, X. & Peltz, G. GSEApy: a comprehensive package for performing gene set enrichment analysis in Python. Bioinformatics 39, btac757 (2023).

