## Supplementary Figures and SI for "Micro-evolution of phage-bacteria interactions in natural populations"

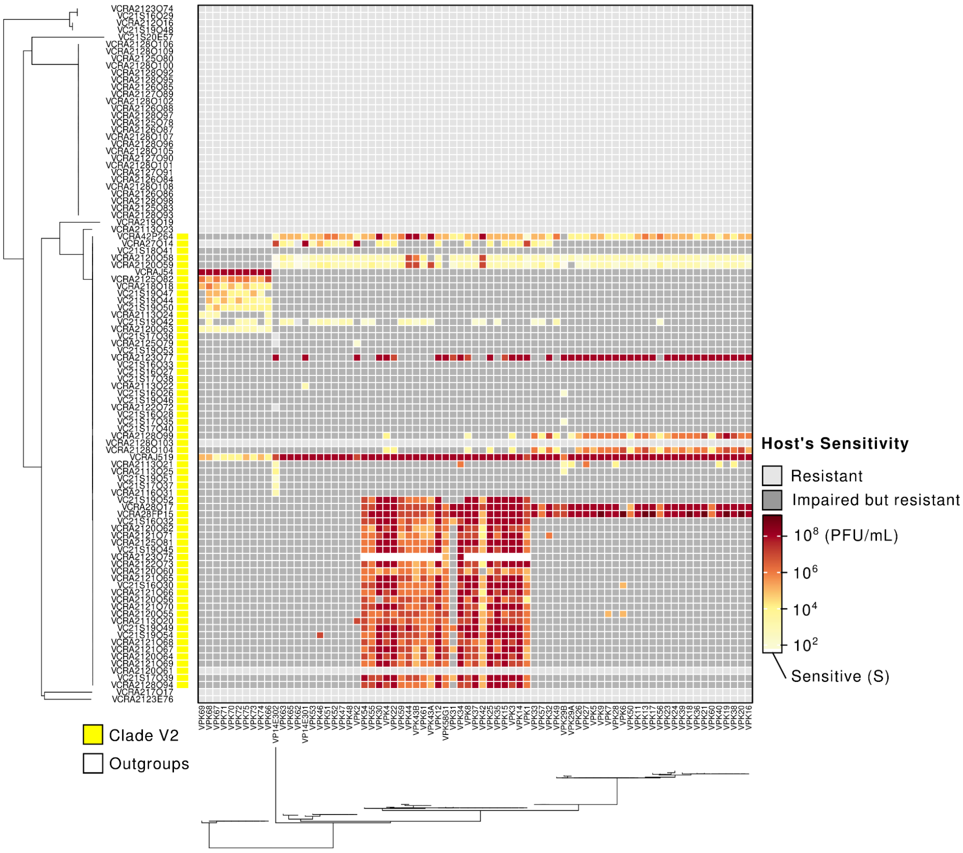


***Figure S1: Module V2, expanded to hosts outside clade V2 (Outgroups).*** All *V. crassostreae* strains (indicated in the left phylogeny) that are outgroups to clade V2 are experimentally confirmed to be “Resistant” to the phages infecting clade V2 hosts.

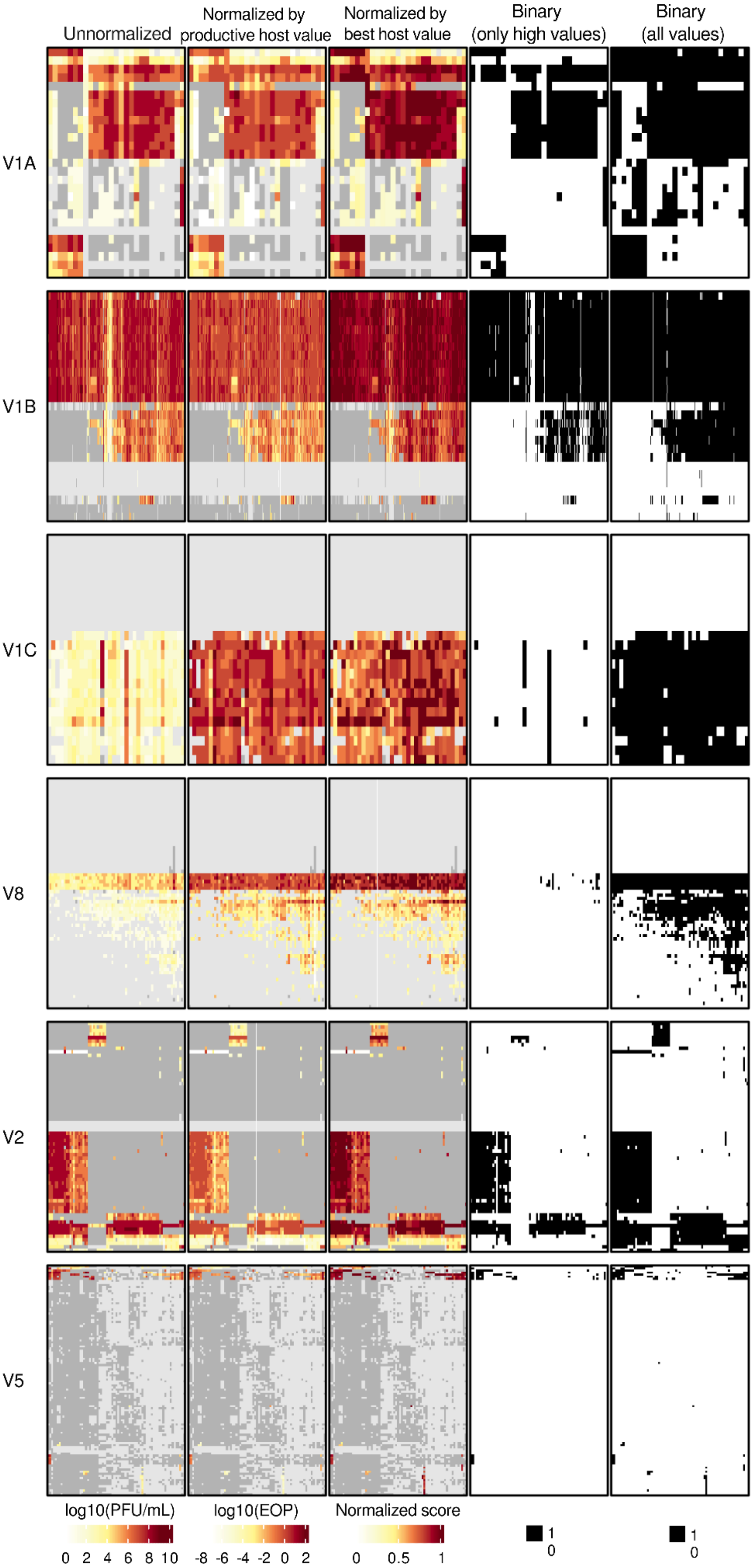


***Figure S2**: **Different ways of representing infection**.* For each matrix, the first column presents the raw quantitative data, in which infection efficiency is represented by the PFU/mL value. The second column presents the EOP matrix, in which the PFU/mL obtained on each host for a given phage is normalized to the value obtained on its propagation host. The third column presents the matrix where the infection profile of a phage is normalized by the maximal PFU/mL observed for that phage. The fourth column mimics what would have been observed in a binary assay, typically performed with high-titer phage lysates, making it primarily sensitive to interactions that generate phage progeny above the assay's detection threshold (e.g. $10^6$ PFU/mL). The fifth column is the binarized version of the quantitative matrix, where each positive PFU/mL is coded as 1, while “resistant” and “impaired but resistant” phenotypes are coded as 0.

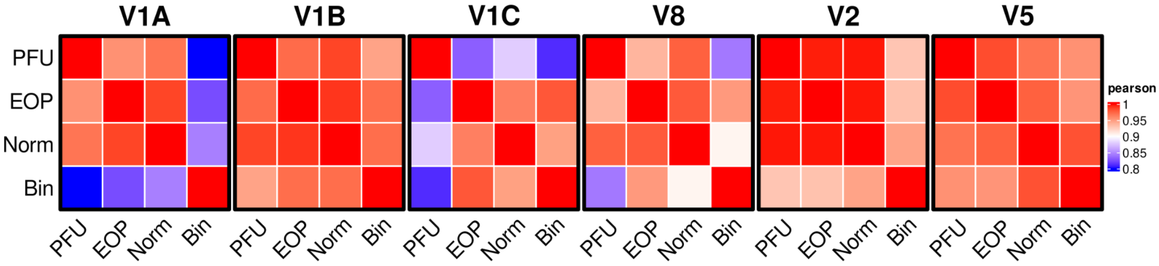


***Figure S3***. ***Correlation between the different infection scores***. For each matrix, the heatmap shows the pairwise Pearson correlations between the raw quantitative data (PFU), the propagation host-normalized data (EOP), the best host-normalized data (Norm), and the binarized data where any positive PFU/mL is converted to 1 (Bin).

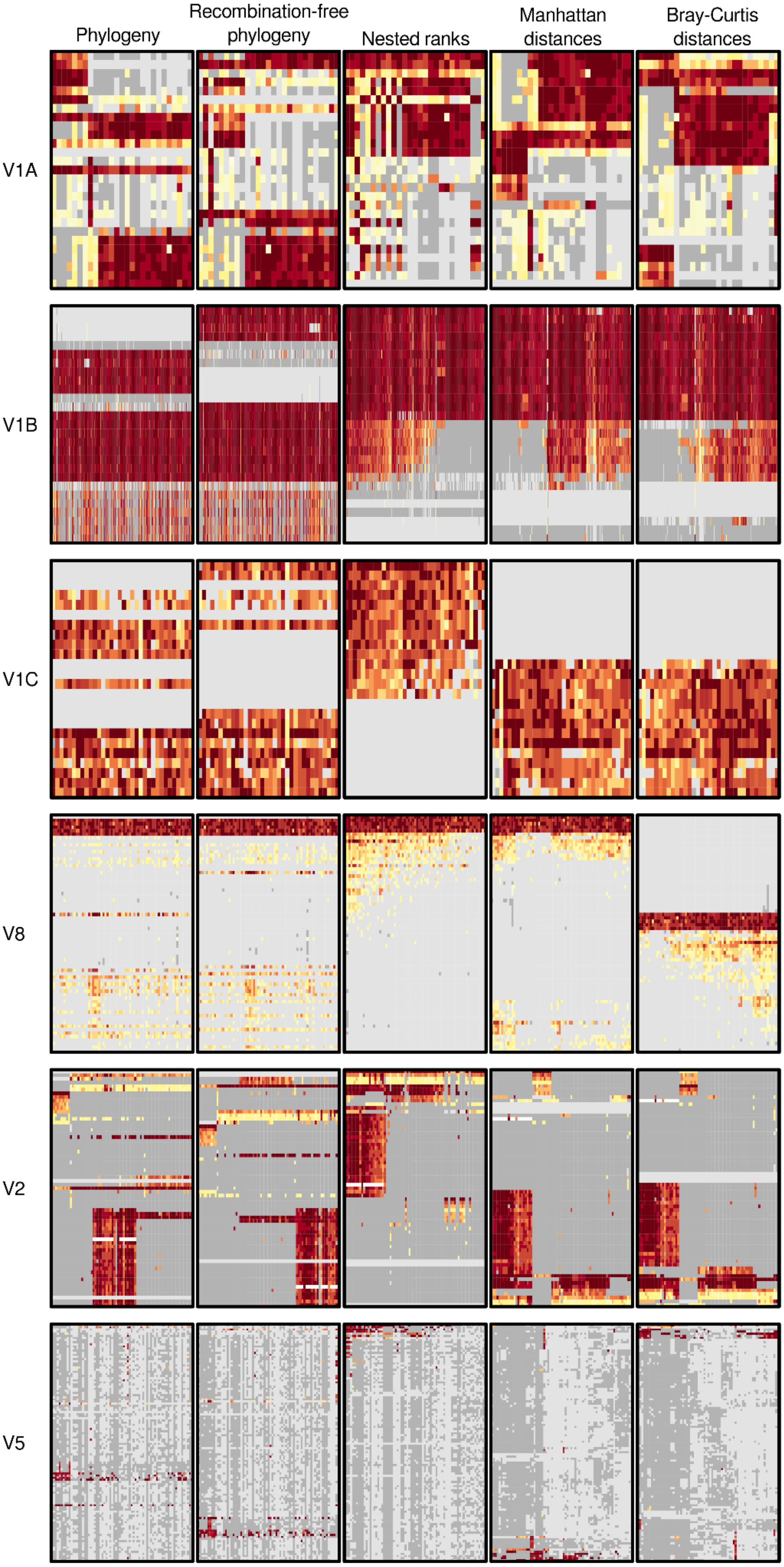


***Figure S4**. **Different ways of visualizing a matrix***. For each normalized quantitative matrix, the first column shows the ordering of bacterial strains (rows) and phages (columns) according to their positions in their respective core-genome phylogenies. The second column is the same as the first, albeit with recombination-free phylogenies. The third column orders bacterial strains and phages according to their nested ranks, thereby optimizing the visualization of nestedness. The fourth and fifth columns show the hierarchical clustering of the matrix with either the Manhattan or the Bray-Curtis distance metric.

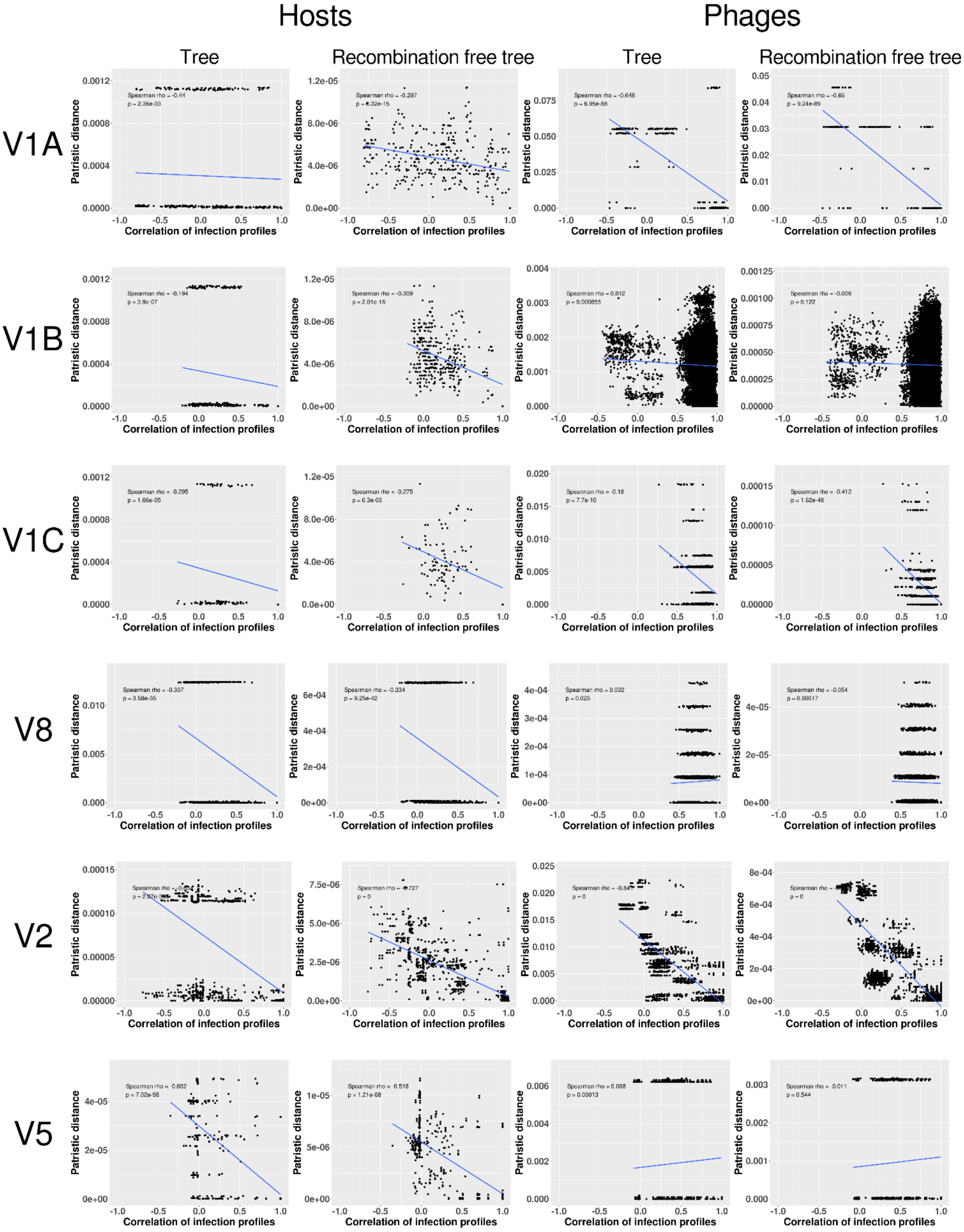


**Figure S5. Correlation of infection profiles as a function of phylogenetic distance.** Each row represents a matrix, and each column corresponds to one of four phylogenies: host, recombination-free host, phage, and recombination-free phage. On each scatterplot, each point represents a pair of hosts or phages and shows the Spearman correlation between their infection profiles as a function of their patristic distance in the corresponding phylogeny.

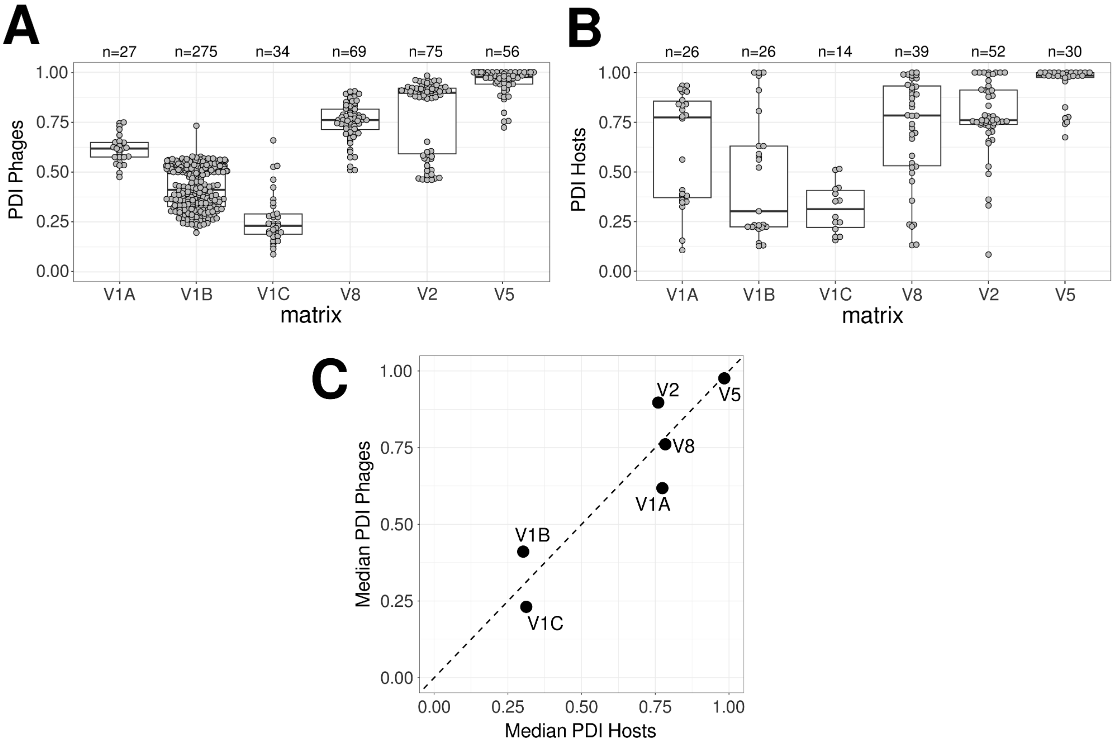


***Figure S6.*** **Host range variation among phages across matrices*. A.*** The degree of specialisation of each phage within a matrix is quantified using the Paired Differences Index (PDI); lower PDI values indicate more generalist phages. **B**. The same index is computed for hosts. **C**. The median of the distributions in phages is plotted against that in hosts.

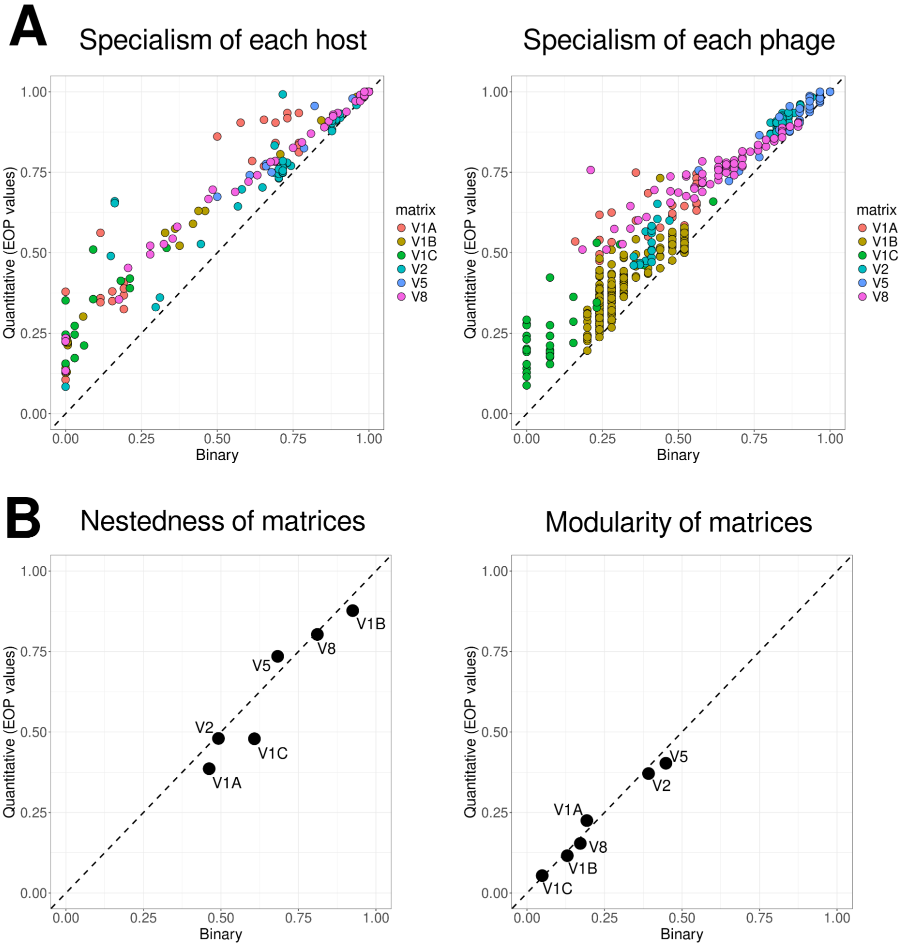


**Figure S7. *Comparison of metrics for the assessment of phage-bacteria interactions between binary and quantitative data*** (EOP matrices). **A.** Specialization measured by the Paired Difference Index (Poisot et al. 2011) for each host and phage, colored according to their matrix of origin (mean delta PDI = +0.09 increasing to +0.14 when binary PDI < 0.5). **B**. Nestedness (WINE) and modularity (Newman’s Q) for each matrix.

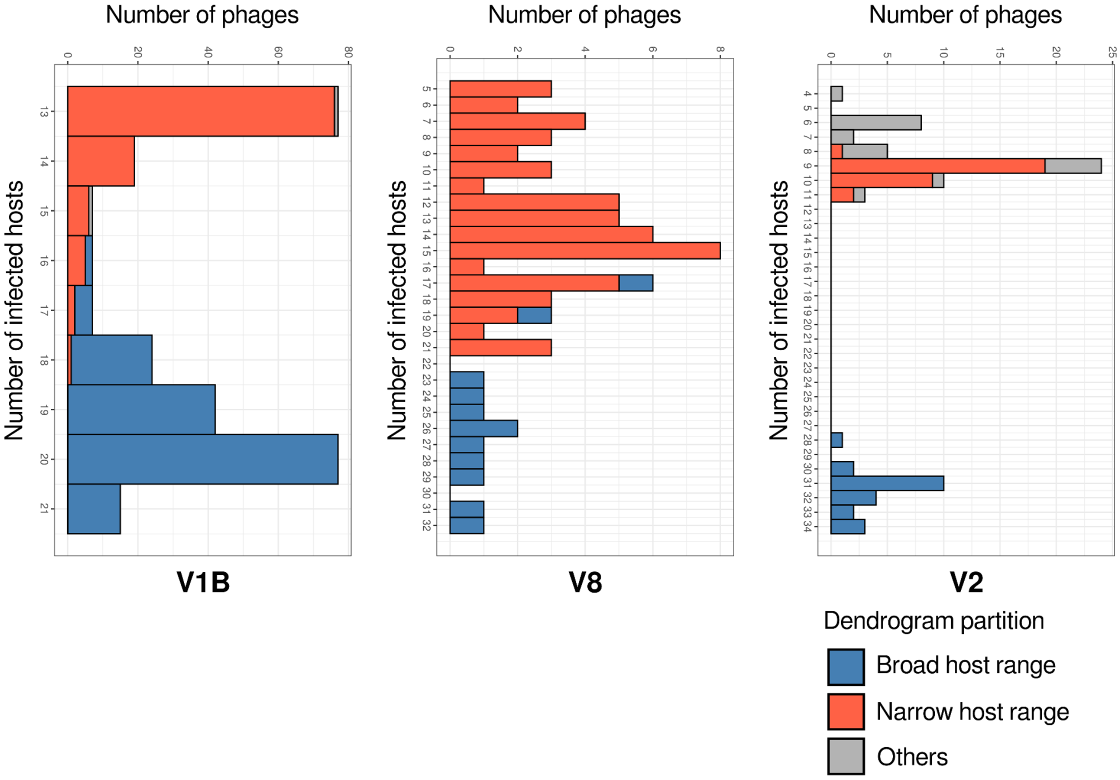



***Figure S8. Distribution of the number of infected hosts across the phage genus.*** Partition by hierarchical clustering in Figure 3d effectively separates phages by their host range.

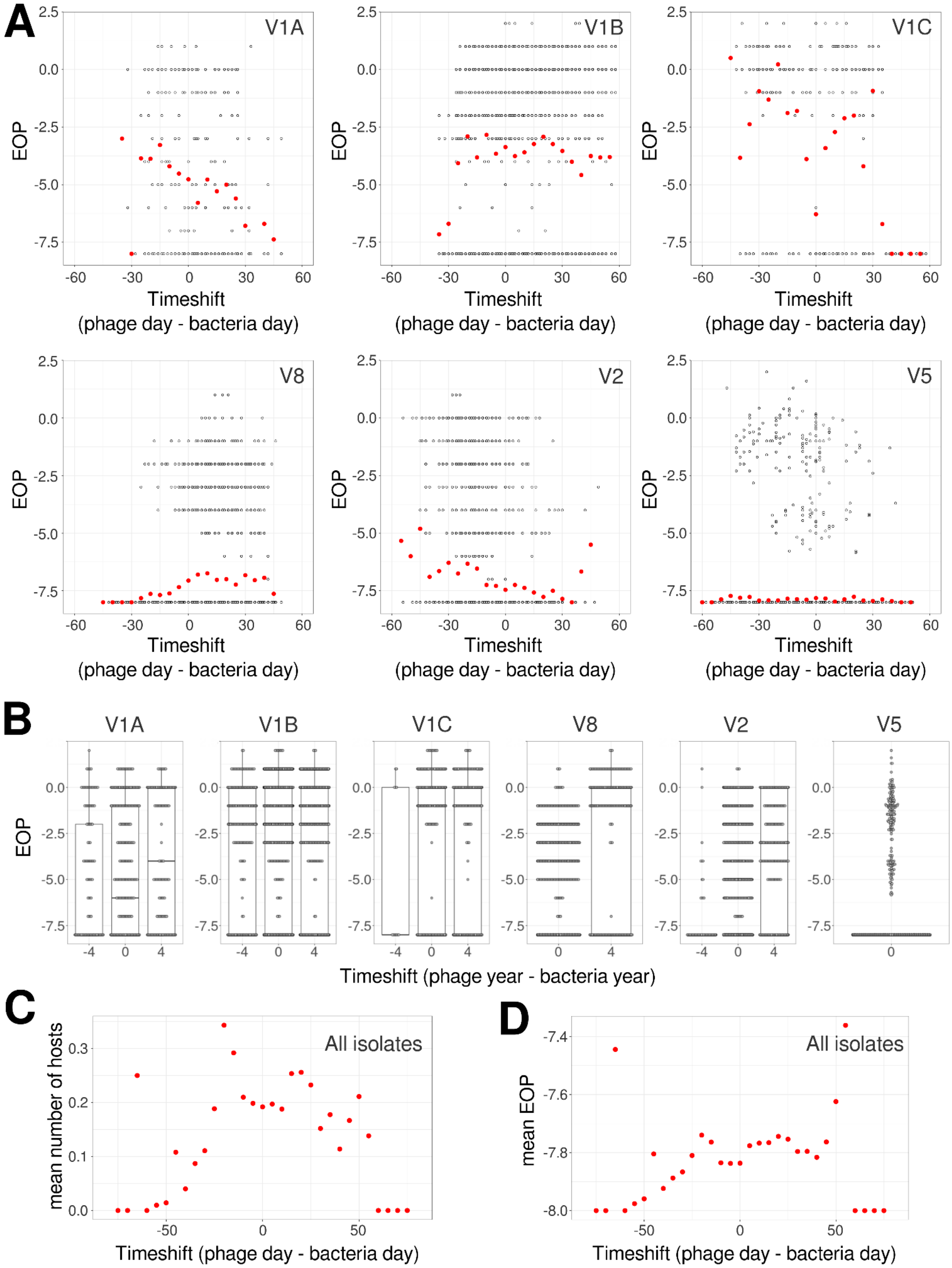


***Figure S9. Infection efficiency as a function of timeshift.*** **A**. In each matrix, every black dot represents the EOP of a specific phage-host pair, plotted against the shift in their sampling day during the 2021 campaign. The red dot indicates the average EOP calculated for phage-host pairs grouped into 5-day bins. **B**. For each matrix, the boxplot shows the distribution of EOP values for host-phage pairs according to the shift in their sampling year. **C**. Considering all host-phage pairs from the 2021 dataset, each point represents the average number of infectable hosts per phage across 5-day bins. **D**. Using the same 2021 dataset, each point indicates the average EOP of phages within 5-day bins.

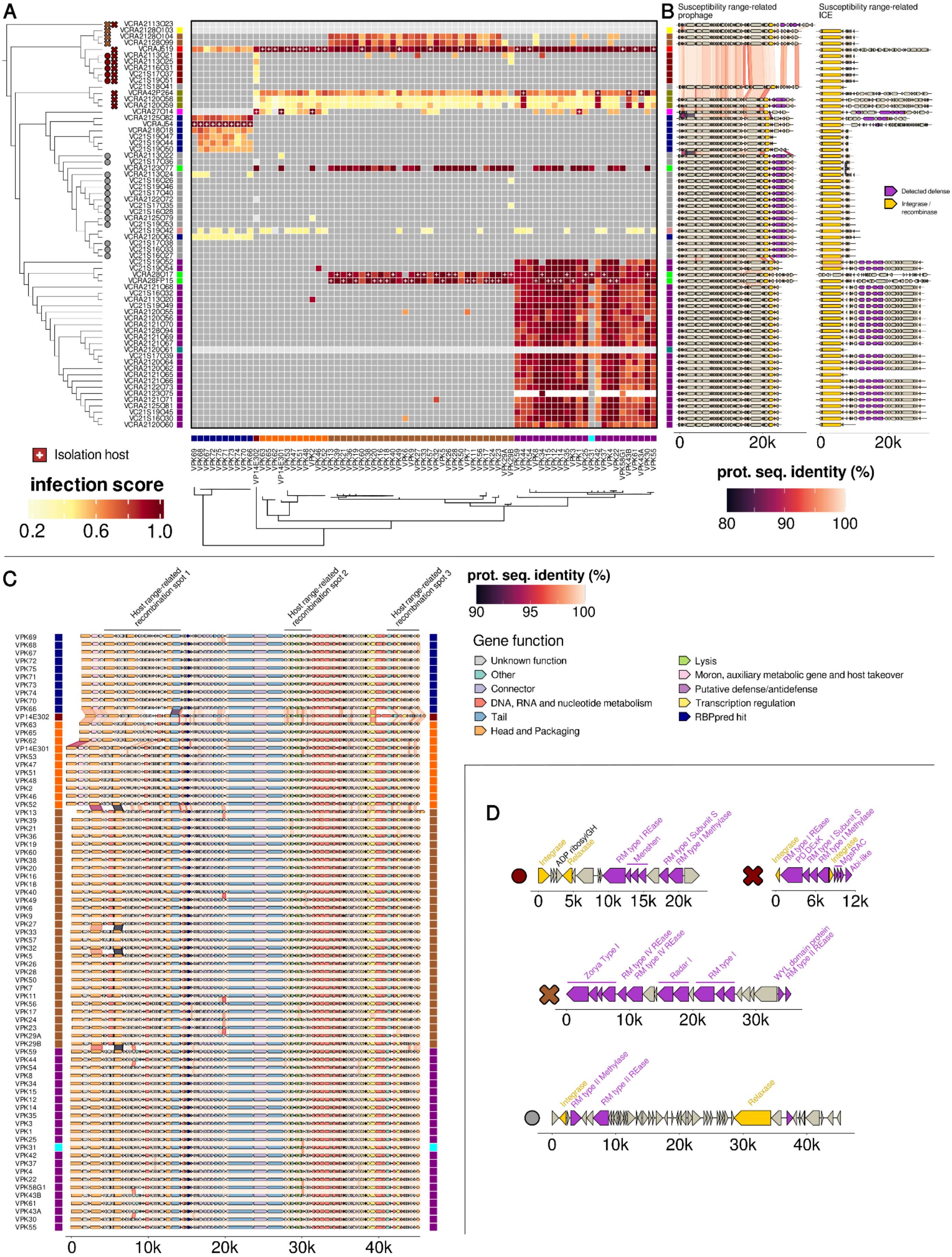


***Figure S10. Genetic and evolutionary bases of the nested and modular phage-bacteria interaction matrix V2.*** **A.** Heatmap of the interaction matrix. **B**. Synteny plot illustrating different variants of a prophage and an integrative and conjugative element (ICE) associated with variation in bacterial susceptibility profiles. **C**. Synteny plot of all phage genomes. Three recombination hotspots linked to host range variation are indicated above. Phage interaction profiles (colored rectangles) are mapped onto each genome. **D**. Genetic determinants underlying selected bacterial interaction profiles. Crosses indicate the absence of a genomic island in the interaction profile of interest, whereas circles indicate genomic islands specifically associated with that profile.

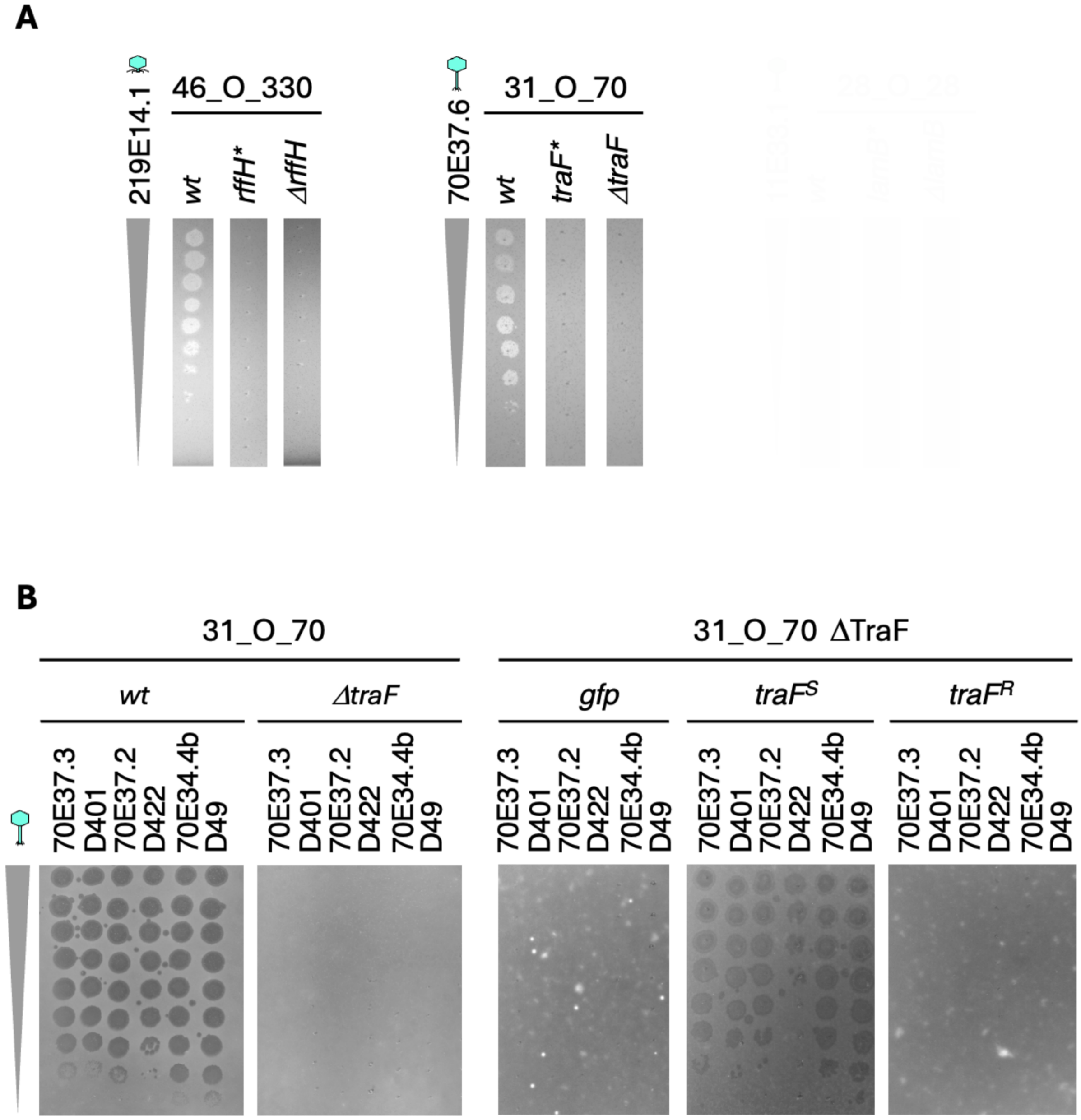



***Figure S11. Experimental identification and validation of candidate phage receptors.*** **A.** Spontaneous phage-resistant mutants were isolated from the bacterial hosts used for phage isolation and propagation. Ten mutants were selected for whole-genome sequencing, revealing single-nucleotide polymorphisms, indels, and insertions. Candidate receptor genes carrying nonsense, frameshift, or nonsynonymous mutations included *rffH*, encoding a dTDP-glucose pyrophosphorylase involved in LPS biosynthesis in strain 46_O_330 (module V1A); *traF*, encoding the conjugal transfer protein TraF in strain 31_O_70 (module V1B). Deletion of each candidate gene abolished both plaque formation and clearing, supporting its involvement in phage adsorption or an early step of infection. Images show spot assays using serial dilutions of phages 219E14.1 (V1A; turquoise podovirus icon), 70E37.6 (V1B; turquoise siphovirus icon). **B.** The role of TraF in infection was tested using six representative phages from module V1B (turquoise siphovirus icons). Plaque formation was compared on wild-type strain 31_O_70, its Δ*traF* derivative, and the deletion mutant carrying a plasmid expressing either the susceptible-host *traF* allele ($traF^S$), the resistant-host allele ($traF^R$), or *gfp* as a control. Genes were constitutively expressed from the $P_{LAC}$ promoter. Only $traF^S$ restored susceptibility to all six phages.

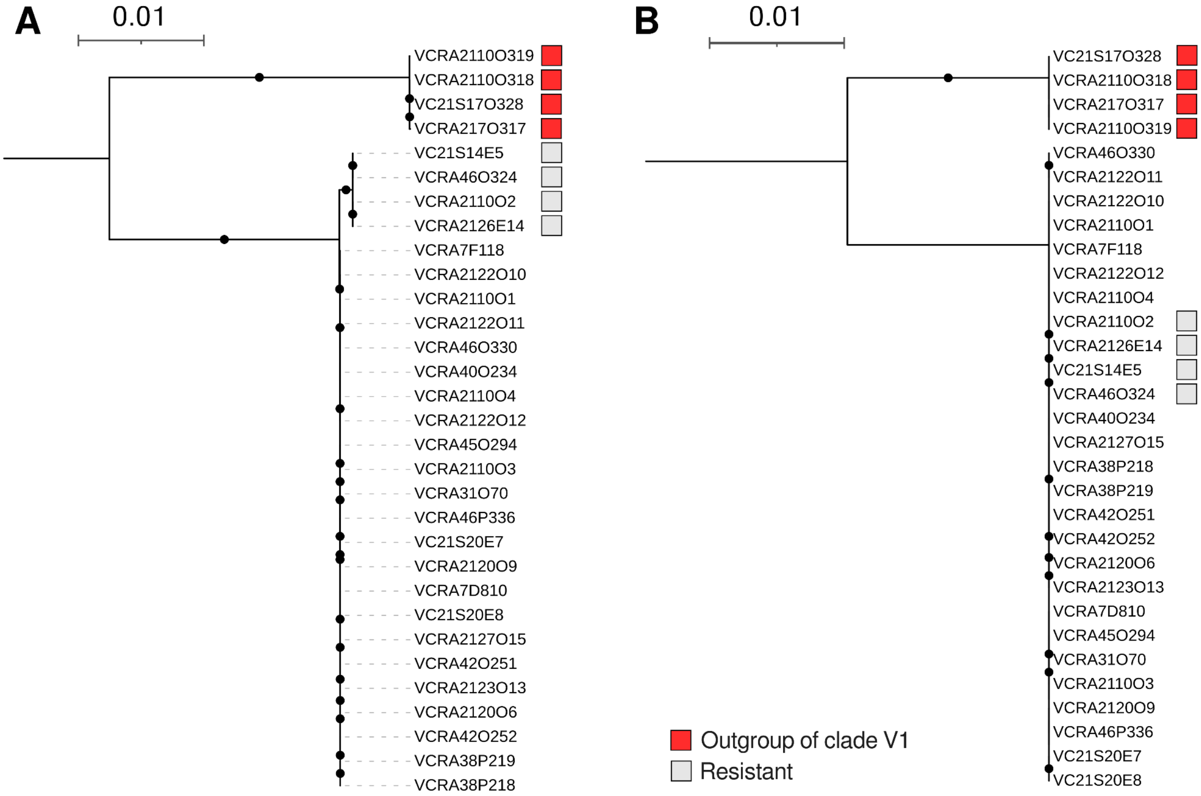


***Figure S12. Recombination-agnostic and recombination-free core-genome phylogenies of clade V1 host genomes.*** **A.** The canonical phylogeny. Resistant genomes appear more divergent in core genes as the other genomes from clade V1. **B**. The recombination free phylogeny. Once recombination tracks are masked, resistant genomes have the same level of divergence as the other genomes, highlighting that it is recombination that introduced the divergence in their core genes.

The following document presents the definition of all infection profiles in matrices V1A, V1B, V1C, V8, V2 and V5, respectively.

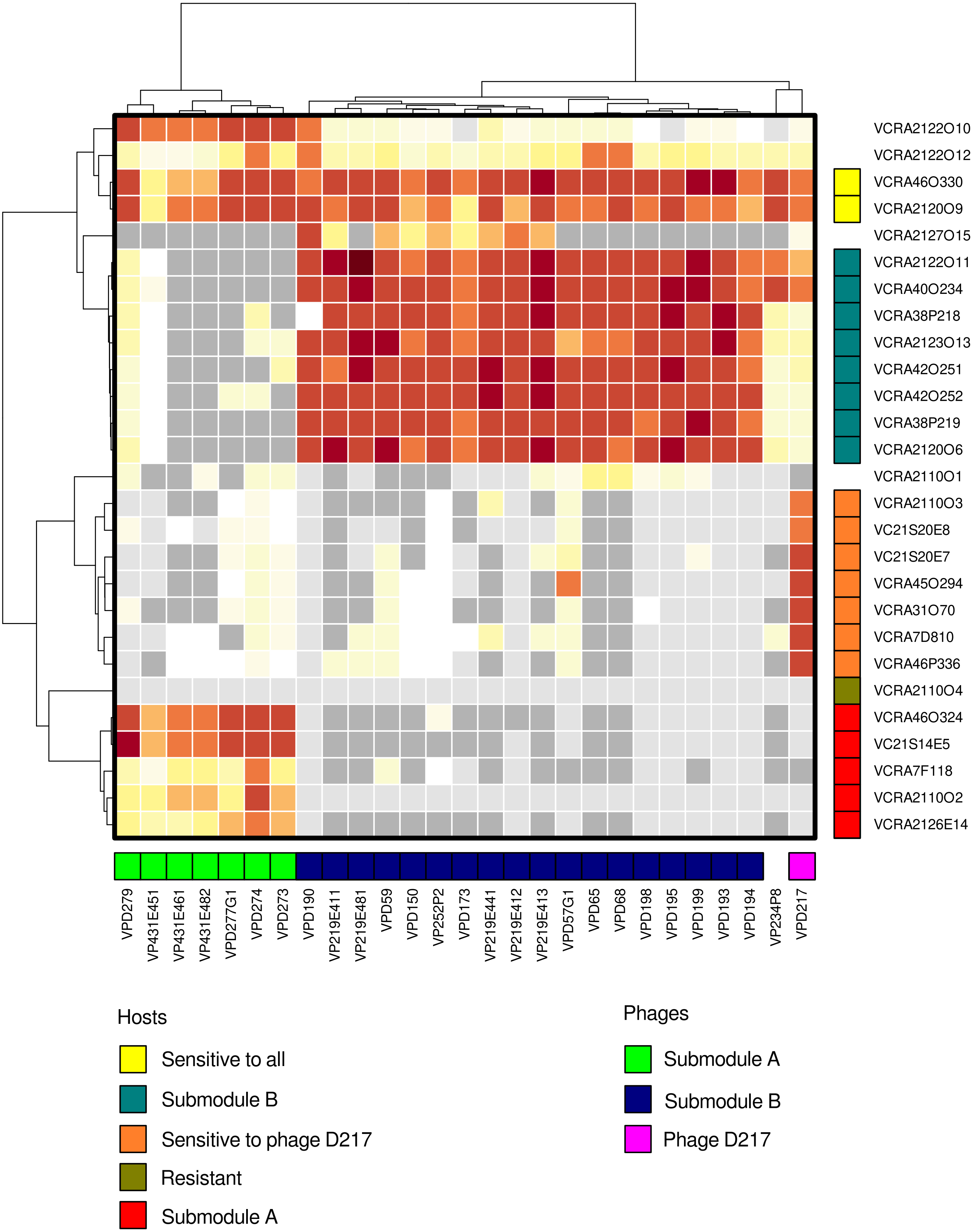

VCRA2122O10
VCRA2122O12
VCRA46O330
VCRA2120O9
VCRA2127O15
VCRA2122O11
VCRA40O234
VCRA38P218
VCRA2123O13
VCRA42O251
VCRA42O252
VCRA38P219
VCRA2120O6
VCRA2110O1
VCRA2110O3
VC21S20E8
VC21S20E7
VCRA45O294
VCRA31O70
VCRA7D810
VCRA46P336
VCRA2110O4
VCRA46O324
VC21S14E5
VCRA7F118
VCRA2110O2
VCRA2126E14
VPD279
VP431E451
VP431E461
VP431E482
VPD277G1
VPD274
VPD273
VPD190
VP219E411
VP219E481
VPD59
VPD150
VP252P2
VPD173
VP219E441
VP219E412
VP219E413
VPD57G1
VPD65
VPD68
VPD198
VPD195
VPD199
VPD193
VPD194
VP234P8
VPD217
Hosts
Sensitive to all
Submodule B
Sensitive to phage D217
Resistant
Submodule A
Phages
Submodule A
Submodule B
Phage D217

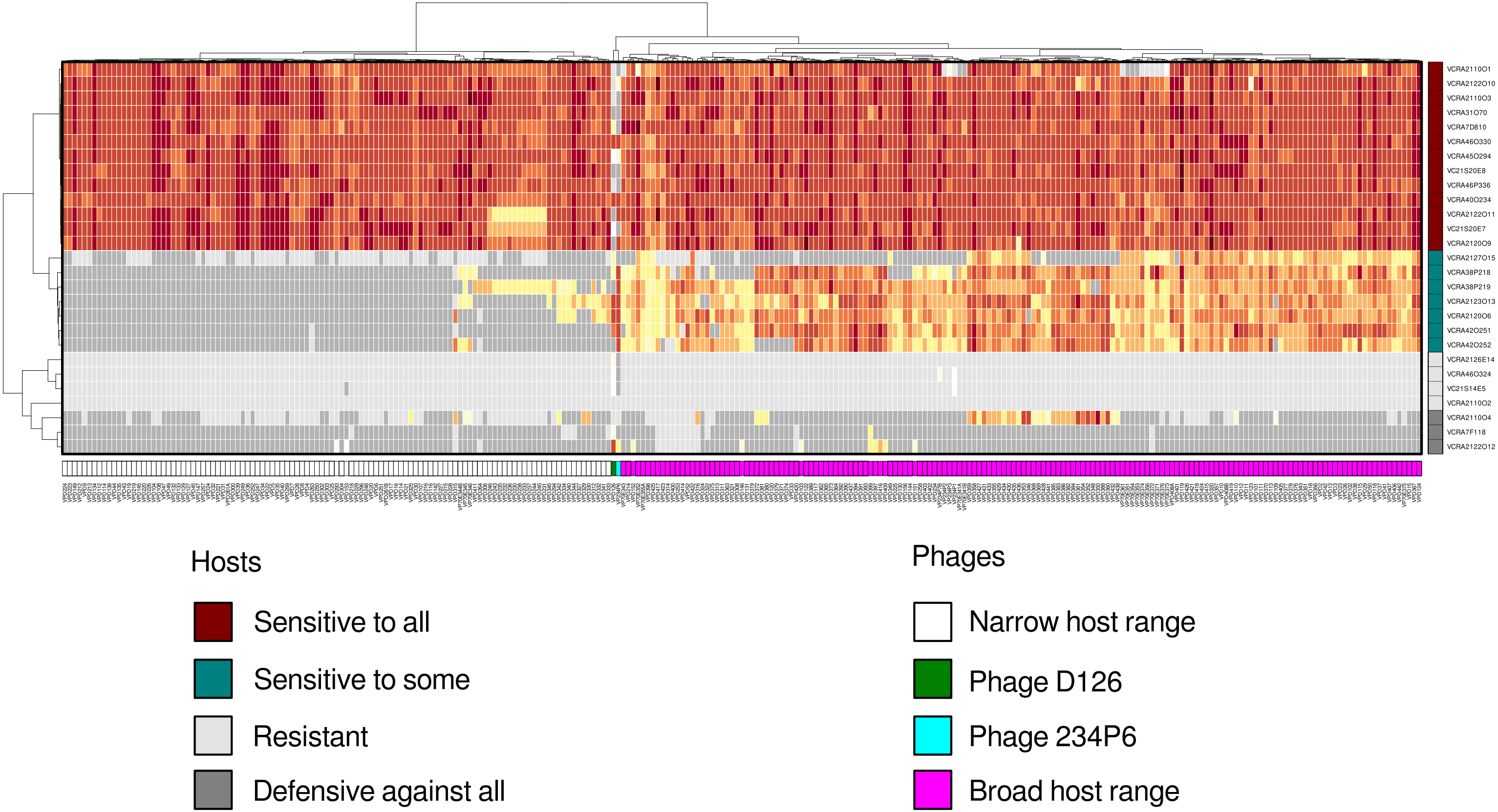

VCRA2110O1
VCRA2122O10
VCRA2110O3
VCRA31O70
VCRA7D810
VCRA46O330
VCRA45O294
VC21S20E8
VCRA46P336
VCRA40O234
VCRA2122O11
VC21S20E7
VCRA2120O9
VCRA2127O15
VCRA38P218
VCRA38P219
VCRA2123O13
VCRA2120O6
VCRA42O251
VCRA42O252
VCRA2126E14
VCRA46O324
VC21S14E5
VCRA2110O2
VCRA2110O4
VCRA7F118
VCRA2122O12
VPD224
VPD223
VPD149
VPD212
VPD9
VPD213
VPD134
VPD112
VPD114
VPD138
VPD44
VPD135
VPD43
VPD19
VPD219
VPD145
VPD220
VPD226
VPD104
VPD108
VPD47
VPD49
VPD132
VPD133
VPD129
VPD127
VPD45
VPD147
VPD257
VPD24
VPD32
VPD221
VPD31
VPD261A
VPD300
VPD39
VPD249
VPD36
VPD252
VPD247
VPD34
VPD22
VPD5
VPD35
VPD40
VPD259
VPD7
VPD28
VPD8
VPD4
VPD263
VPD250
VPD302
VPD303
VPD25
VPD293
VPD304
VPD153
VPD218
VPD229
VPD296
VPD248
VPD20
VPD6
VPD251
VPD261B
VPD17
VPD16
VPD14
VPD21
VPD325
VPD30
VPD107
VPD216
VPD116
VPD142
VPD227
VPD215
VPD228
VPD315
VP70E344B
VP70E345
VP70E346
VPD411
VPD264
VPD306
VPD246
VPD243
VPD235
VPD232
VPD236
VPD230
VPD238
VPD233
VPD237
VPD244
VPD245
VPD231
VPD345
VPD294
VPD342
VPD334
VPD340
VPD344
VPD327
VPD329
VPD330
VPD312
VPD332
VPD341
VPD333
VPD126
VP234P6
VP70E343
VPD214
VPD152
VP70E352
VP70E355A
VPD398
VPD425
VPD417
VPD423
VPD314
VPD400
VPD253
VPD414
VPD52
VPD422
VPD316
VPD324
VPD322
VPD375
VPD313
VPD311
VPD363
VPD321
VPD308
VPD146
VPD131
VPD319
VPD372
VPD381
VPD380
VPD120
VPD379
VPD371
VPD374
VPD33
VPD420
VPD103
VPD122
VPD389
VPD117
VPD362
VPD365
VPD373
VPD364
VPD392
VPD390
VPD437
VPD394
VPD391
VPD393
VPD399
VPD397
VPD416
VPD409
VPD349
VPD225
VPD130
VPD156
VPD144
VPD151
VPD258
VPD403
VPD402
VPD234
VP234P7B
VP234P2
VP234P3
VP234P1
VP70E341A
VP70E341B
VPD359
VPD358
VPD427
VPD431
VPD433
VPD355
VPD429
VPD434
VPD430
VPD435
VPD436
VPD353
VPD346
VPD368
VPD369
VPD428
VPD441
VPD385
VPD383
VPD386
VPD382
VPD384
VPD361
VPD354
VPD352
VPD348
VPD350
VPD388
VPD360
VPD432
VPD438
VP70E361
VP70E351
VP70E354
VP70E353
VP70E374
VP70E356
VP70E372
VP70E371
VP70E376
VP70E373
VPD408A
VPD401
VPD119
VPD426
VPD421
VPD418
VPD424
VPD415
VPD320
VPD357
VPD10
VPD408B
VPD419
VPD110
VPD12
VPD11
VPD123
VPD101
VPD111
VPD370
VPD113
VPD109
VPD405
VPD377
VPD378
VPD376
VPD343
VPD351
VPD18
VPD356
VPD2
VPD42
VPD13
VPD3
VPD23
VPD26
VPD102
VPD38
VPD115
VPD29
VPD50
VPD118
VPD37
VPD41
VPD407
VPD406
VPD442
VP70E375
VPD15
VPD367
VPD124
Hosts
Sensitive to all
Sensitive to some
Resistant
Defensive against all
Phages
Narrow host range
Phage D126
Phage 234P6
Broad host range

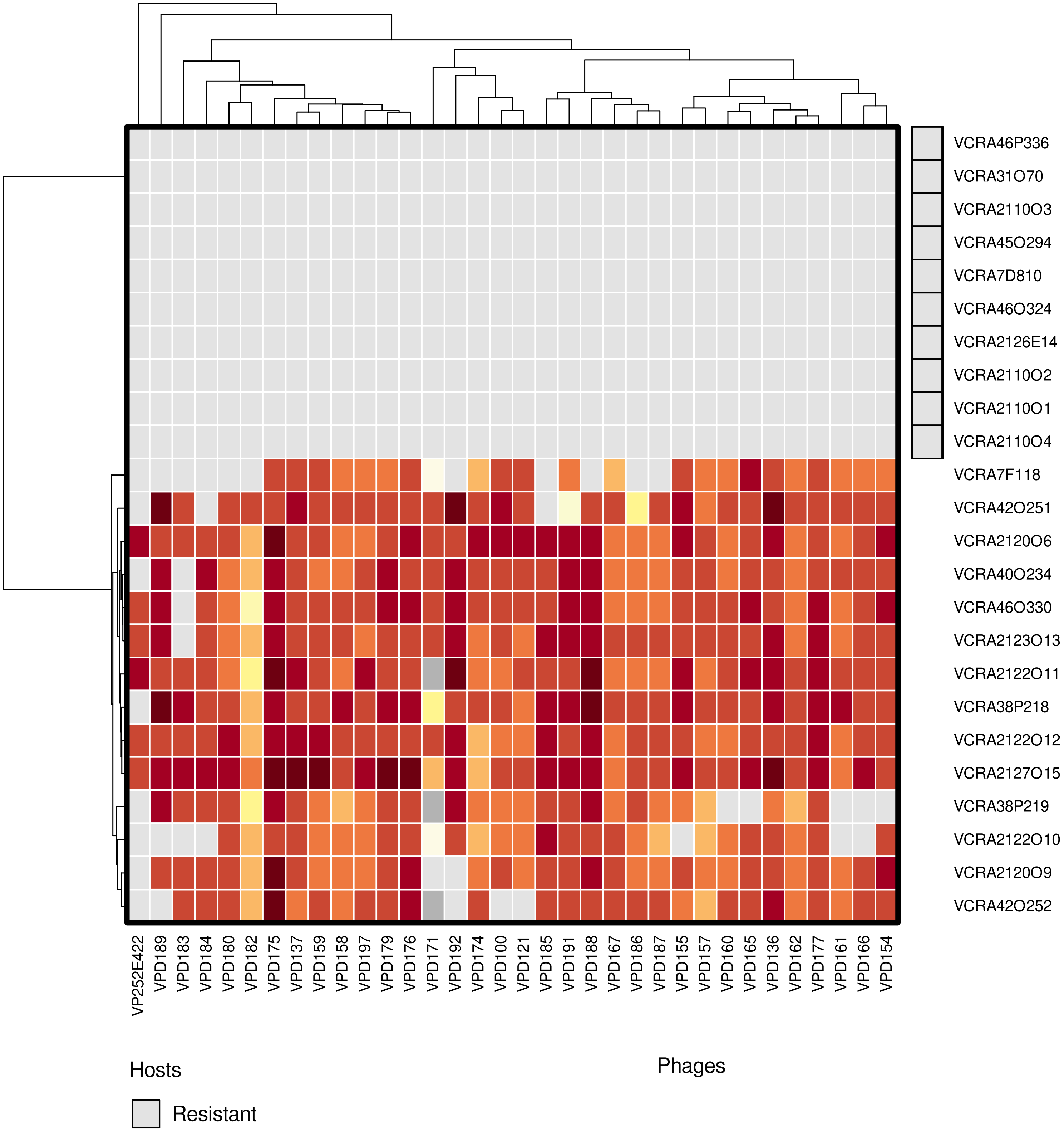

VCRA46P336
VCRA31O70
VCRA2110O3
VCRA45O294
VCRA7D810
VCRA46O324
VCRA2126E14
VCRA2110O2
VCRA2110O1
VCRA2110O4
VCRA7F118
VCRA42O251
VCRA2120O6
VCRA40O234
VCRA46O330
VCRA2123O13
VCRA2122O11
VCRA38P218
VCRA2122O12
VCRA2127O15
VCRA38P219
VCRA2122O10
VCRA2120O9
VCRA42O252
VP252E422
VPD189
VPD183
VPD184
VPD180
VPD182
VPD175
VPD137
VPD159
VPD158
VPD197
VPD179
VPD176
VPD171
VPD192
VPD174
VPD100
VPD121
VPD185
VPD191
VPD188
VPD167
VPD186
VPD187
VPD155
VPD157
VPD160
VPD165
VPD136
VPD162
VPD177
VPD161
VPD166
VPD154
Hosts
Resistant
Phages

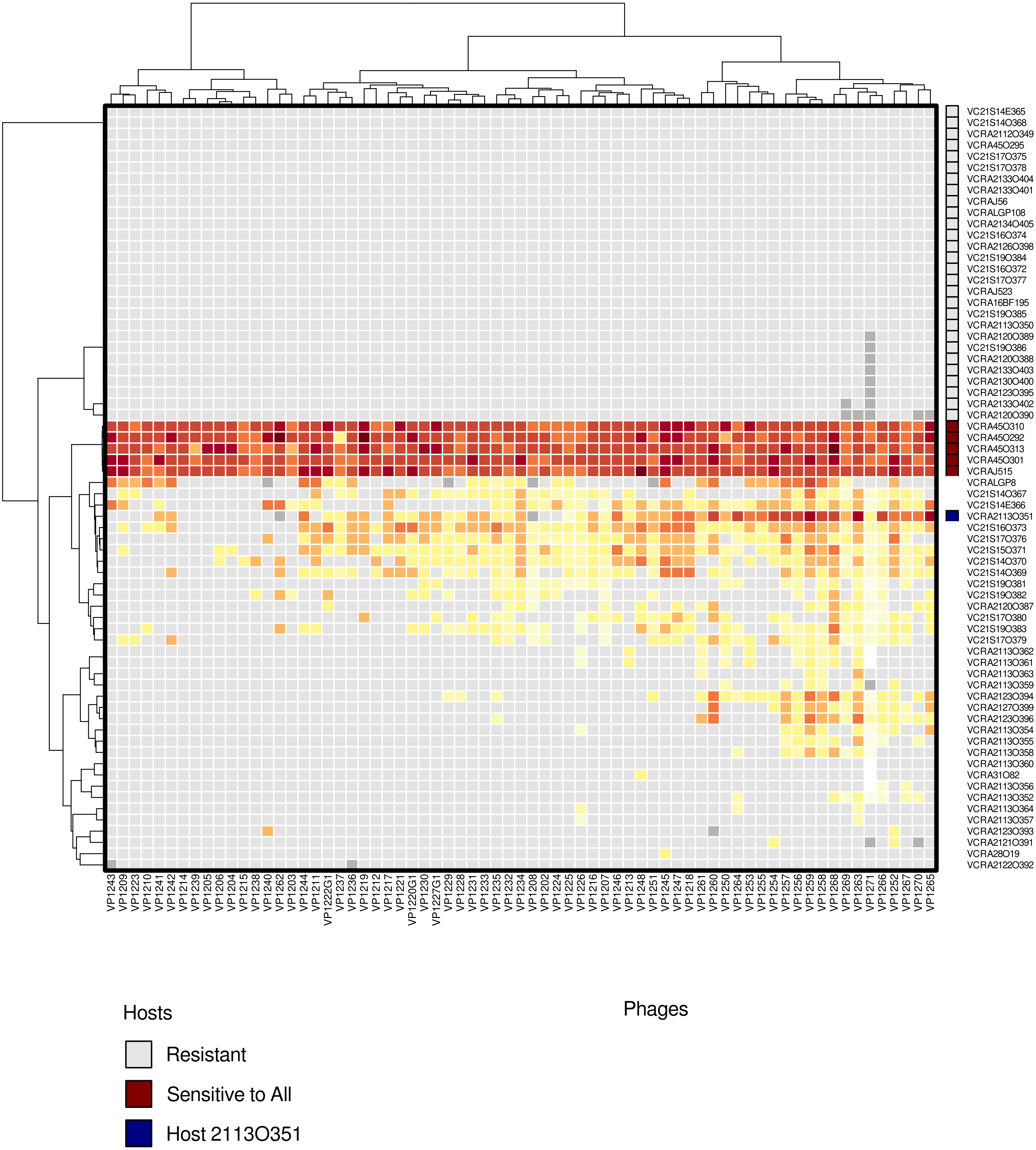

VC21S14E365
VC21S14O368
VCRA2112O349
VCRA45O295
VC21S17O375
VC21S17O378
VCRA2133O404
VCRA2133O401
VCRAJ56
VCRALGP108
VCRA2134O405
VC21S16O374
VCRA2126O398
VC21S19O384
VC21S16O372
VC21S17O377
VCRAJ523
VCRA16BF195
VC21S19O385
VCRA2113O350
VCRA2120O389
VC21S19O386
VCRA2120O388
VCRA2133O403
VCRA2130O400
VCRA2123O395
VCRA2133O402
VCRA2120O390
VCRA45O310
VCRA45O292
VCRA45O313
VCRA45O301
VCRAJ515
VCRALGP8
VC21S14O367
VC21S14E366
VCRA2113O351
VC21S16O373
VC21S17O376
VC21S15O371
VC21S14O370
VC21S14O369
VC21S19O381
VC21S19O382
VCRA2120O387
VC21S17O380
VC21S19O383
VC21S17O379
VCRA2113O362
VCRA2113O361
VCRA2113O363
VCRA2113O359
VCRA2123O394
VCRA2127O399
VCRA2123O396
VCRA2113O354
VCRA2113O355
VCRA2113O358
VCRA2113O360
VCRA31O82
VCRA2113O356
VCRA2113O352
VCRA2113O364
VCRA2113O357
VCRA2123O393
VCRA2121O391
VCRA28O19
VCRA2122O392
VP1243
VP1209
VP1223
VP1210
VP1241
VP1242
VP1214
VP1239
VP1205
VP1206
VP1204
VP1215
VP1238
VP1240
VP1262
VP1203
VP1244
VP1211
VP1222G1
VP1237
VP1236
VP1219
VP1212
VP1217
VP1221
VP1220G1
VP1230
VP1227G1
VP1229
VP1228
VP1231
VP1233
VP1235
VP1232
VP1234
VP1208
VP1202
VP1224
VP1225
VP1226
VP1216
VP1207
VP1246
VP1213
VP1248
VP1251
VP1245
VP1247
VP1218
VP1261
VP1260
VP1250
VP1264
VP1253
VP1255
VP1254
VP1257
VP1256
VP1259
VP1258
VP1268
VP1269
VP1263
VP1271
VP1266
VP1252
VP1267
VP1270
VP1265
Hosts
Resistant
Sensitive to All
Host 2113O351
Phages

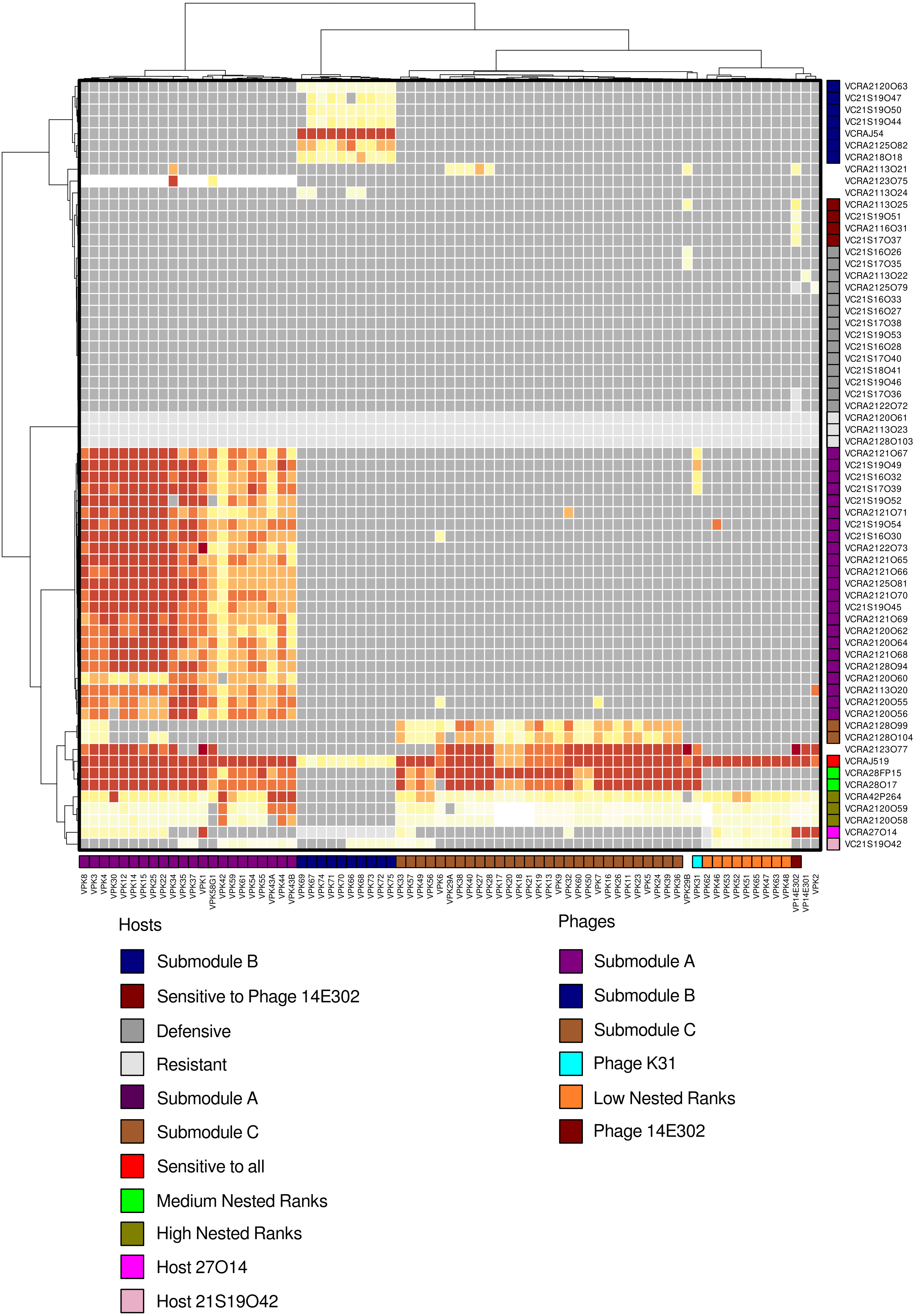

VCRA2120O63
VC21S19O47
VC21S19O50
VC21S19O44
VCRAJ54
VCRA2125O82
VCRA218O18
VCRA2113O21
VCRA2123O75
VCRA2113O24
VCRA2113O25
VC21S19O51
VCRA2116O31
VC21S17O37
VC21S16O26
VC21S17O35
VCRA2113O22
VCRA2125O79
VC21S16O33
VC21S16O27
VC21S17O38
VC21S19O53
VC21S16O28
VC21S17O40
VC21S18O41
VC21S19O46
VC21S17O36
VCRA2122O72
VCRA2120O61
VCRA2113O23
VCRA2128O103
VCRA2121O67
VC21S19O49
VC21S16O32
VC21S17O39
VC21S19O52
VCRA2121O71
VC21S19O54
VC21S16O30
VCRA2122O73
VCRA2121O65
VCRA2121O66
VCRA2125O81
VCRA2121O70
VC21S19O45
VCRA2121O69
VCRA2120O62
VCRA2120O64
VCRA2121O68
VCRA2128O94
VCRA2120O60
VCRA2113O20
VCRA2120O55
VCRA2120O56
VCRA2128O99
VCRA2128O104
VCRA2123O77
VCRAJ519
VCRA28FP15
VCRA28O17
VCRA42P264
VCRA2120O59
VCRA2120O58
VCRA27O14
VC21S19O42
VPK8
VPK3
VPK4
VPK30
VPK12
VPK14
VPK15
VPK25
VPK22
VPK34
VPK35
VPK37
VPK1
VPK58G1
VPK42
VPK59
VPK61
VPK54
VPK55
VPK43A
VPK44
VPK43B
VPK69
VPK67
VPK74
VPK71
VPK70
VPK66
VPK68
VPK73
VPK72
VPK75
VPK33
VPK57
VPK49
VPK56
VPK6
VPK29A
VPK38
VPK40
VPK27
VPK28
VPK17
VPK20
VPK18
VPK21
VPK19
VPK13
VPK9
VPK32
VPK60
VPK50
VPK7
VPK16
VPK26
VPK11
VPK23
VPK5
VPK24
VPK39
VPK36
VPK29B
VPK31
VPK62
VPK46
VPK53
VPK52
VPK51
VPK65
VPK47
VPK63
VPK48
VP14E302
VP14E301
VPK2
Hosts
Submodule B
Sensitive to Phage 14E302
Defensive
Resistant
Submodule A
Submodule C
Sensitive to all
Medium Nested Ranks
High Nested Ranks
Host 27O14
Host 21S19O42
Phages
Submodule A
Submodule B
Submodule C
Phage K31
Low Nested Ranks
Phage 14E302

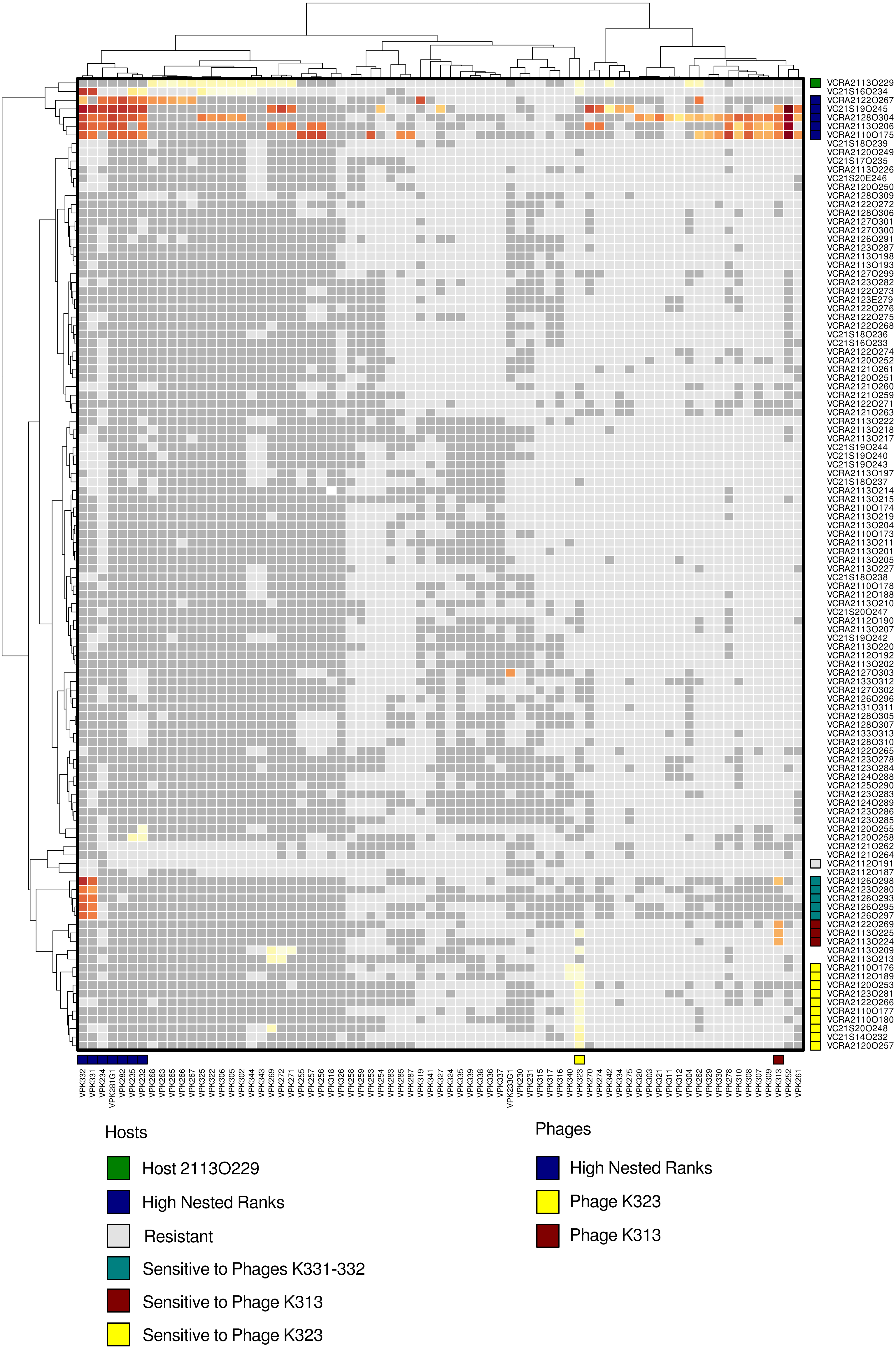


VCRA2113O229
VC21S16O234
VCRA2122O267
VC21S19O245
VCRA2128O304
VCRA2113O206
VCRA2110O175
VC21S18O239
VCRA2120O249
VC21S17O235
VCRA2113O226
VC21S20E246
VCRA2120O250
VCRA2128O309
VCRA2122O272
VCRA2128O306
VCRA2127O301
VCRA2127O300
VCRA2126O291
VCRA2123O287
VCRA2113O198
VCRA2113O193
VCRA2127O299
VCRA2123O282
VCRA2122O273
VCRA2123E279
VCRA2122O276
VCRA2122O275
VCRA2122O268
VC21S18O236
VC21S16O233
VCRA2122O274
VCRA2120O252
VCRA2121O261
VCRA2120O251
VCRA2121O260
VCRA2121O259
VCRA2122O271
VCRA2121O263
VCRA2113O222
VCRA2113O218
VCRA2113O217
VC21S19O244
VC21S19O240
VC21S19O243
VCRA2113O197
VC21S18O237
VCRA2113O214
VCRA2113O215
VCRA2110O174
VCRA2113O219
VCRA2113O204
VCRA2110O173
VCRA2113O211
VCRA2113O201
VCRA2113O205
VCRA2113O227
VC21S18O238
VCRA2110O178
VCRA2112O188
VCRA2113O210
VC21S20O247
VCRA2112O190
VCRA2113O207
VC21S19O242
VCRA2113O220
VCRA2112O192
VCRA2113O202
VCRA2127O303
VCRA2133O312
VCRA2127O302
VCRA2126O296
VCRA2131O311
VCRA2128O305
VCRA2128O307
VCRA2133O313
VCRA2128O310
VCRA2122O265
VCRA2123O278
VCRA2123O284
VCRA2124O288
VCRA2125O290
VCRA2123O283
VCRA2124O289
VCRA2123O286
VCRA2123O285
VCRA2120O255
VCRA2120O258
VCRA2121O262
VCRA2121O264
VCRA2112O191
VCRA2112O187
VCRA2126O298
VCRA2123O280
VCRA2126O293
VCRA2126O295
VCRA2126O297
VCRA2122O269
VCRA2113O225
VCRA2113O224
VCRA2113O209
VCRA2113O213
VCRA2110O176
VCRA2112O189
VCRA2120O253
VCRA2123O281
VCRA2122O266
VCRA2110O177
VCRA2110O180
VC21S20O248
VC21S14O232
VCRA2120O257
VPK332
VPK331
VPK234
VPK281G1
VPK282
VPK235
VPK232
VPK268
VPK263
VPK265
VPK266
VPK267
VPK325
VPK322
VPK306
VPK305
VPK302
VPK344
VPK343
VPK269
VPK272
VPK271
VPK255
VPK257
VPK256
VPK318
VPK326
VPK258
VPK259
VPK253
VPK254
VPK283
VPK285
VPK287
VPK319
VPK341
VPK327
VPK324
VPK335
VPK339
VPK338
VPK336
VPK337
VPK233G1
VPK230
VPK231
VPK315
VPK317
VPK316
VPK340
VPK323
VPK270
VPK274
VPK342
VPK334
VPK275
VPK320
VPK303
VPK321
VPK311
VPK312
VPK304
VPK262
VPK329
VPK330
VPK278
VPK310
VPK308
VPK307
VPK309
VPK313
VPK252
VPK261
Hosts
Host 2113O229
High Nested Ranks
Resistant
Sensitive to Phages K331-332
Sensitive to Phage K313
Sensitive to Phage K323
Phages
High Nested Ranks
Phage K323
Phage K313
